# Protein dosage decouples MYT1L repression and activation

**DOI:** 10.64898/2026.12.01.770546

**Authors:** Colin P. Florian, Joseph D. Dougherty

**Author notes:** Corresponding author: Dr. Joseph D. Dougherty, Washington University School of Medicine Department of Psychiatry, Department of Genetics 4370 Duncan Ave., St. Louis, MO 63110-1110.

## Abstract

Myelin transcription factor 1-like (MYT1L) is a neural transcription factor essential for neuronal maturation, and heterozygous loss-of-function (LoF) mutations in *MYT1L* cause neurodevelopmental disorders. Using a small number of reporter constructs, MYT1L has been observed to act as both a transcriptional repressor and an activator. However, it is not understood how dependency on sequence motifs and MYT1L protein abundance mediate this bifunctional mechanism at the thousands of *in vivo* MYT1L targets in the brain. Therefore, to systematically define how MYT1L concentration and promoter motif architecture control gene expression, we developed a high-throughput promoter Massively Parallel Reporter Assay (MPRA) across 214 MYT1L-bound genomic loci with and without systematic perturbations of the canonical MYT1L core motif. We combined this MPRA with a Sort-Seq approach isolating discrete MYT1L protein concentrations. We found that MYT1L acts predominantly as a repressor, with the majority of direct target loci showing substantial repression even at the lowest achieved MYT1L dosage. Further, repressed targets demonstrate heightened sensitivity to low MYT1L doses relative to activated targets. In contrast, activated target saturation requires higher MYT1L concentrations. Additionally, noncanonical binding largely mediates regulatory effects, as MYT1L motif perturbations had limited impact. Finally, in comparison to MYT1L^WT^, a patient-specific MYT1L^G527R^ missense variant exhibits enhanced repressor function and decreased response magnitude in activated targets, demonstrating that this mutation produces distinct molecular phenotypes. Our results highlight differential mechanisms underlying repression versus activation and reveal how a pathogenic missense variant alters the transcriptional dose-response landscape associated with this neurodevelopmental gene.

## Introduction

Myelin transcription factor 1-like (MYT1L) is part of the MYT/neural zinc finger (NZF) transcription factor (TF) family and is required for production of functional and mature neurons^1–4^. Human genetic studies have associated heterozygous Loss-of-Function (LoF) mutations in MYT1L with neurodevelopmental disorders including intellectual disability and autism^5–7^. MYT1L LoF mouse models reproduce several features of the clinical phenotype of MYT1L syndrome, including subtle microcephaly, learning challenges, robust hyperactivity, and social deficits^2,4,5,8,9^. In addition to MYT1L LoF, carriers of several missense variants have substantial clinical overlap with LoF carriers and microdeletions at 2p25.3^5,10,11^. Specifically, one recurrent missense variant, c.1585G>A (G527R/G529R, depending on isoform), disrupts one of two central zinc finger domains, which is responsible for protein-DNA contact, causing intellectual disability, speech delay, and early-onset obesity^10^. However, no molecular studies have been reported about how this variant might differentially affect transcription regulation. In contrast, parallel RNA-seq, epigenetic, and MYT1L-binding studies in LoF mice^2,4,5,8,9^ and iPSC models^12^ led to the understanding that MYT1L represses early neurodevelopmental genes to facilitate neuronal differentiation^9^. Further interpretation of that data, as well as earlier RNA-seq studies^1,13^, suggests that MYT1L can act as either an activator or a repressor depending on the promoter target^9^. However, how MYT1L can function as both is poorly understood, and such studies cannot disambiguate direct from indirect effects.

A limited number of early studies with luciferase reporters probed the direct function of MYT1L on regulatory elements^13,14^. Initially, MYT1L was defined as an activator because it increased expression of luciferase reporters carrying either the hRARβ promoter or the Pit-1 enhancer/promoter^14^, which contained one and three canonical MYT1L-binding motifs (5 nucleotide (nt) core motif: AAGTT), respectively. Furthermore, MYT1L induced expression of an *in vitro* reporter with a synthetic promoter carrying seven copies of the 7 nt (AAAGTTT) high affinity motif^13,15,16^. Additionally, MYT1L strongly activated luciferase reporters containing either of the two *A2bp1* promoters, which also harbor multiple copies of the known MYT1L motif^17^. In contrast, several studies demonstrated that MYT1L can act as a repressor of non-neuronal pathways^1,18–22^, thus promoting cell cycle exit and neuronal identity^1^. More recently, MYT1L was shown to repress a subset of early neurodevelopmental genes, which is thought to reinforce later neuronal identity and maturity^23^. Likewise, and contrasting the luciferase studies above, Mall et al. (2017)^1^ reported the core AAGTT motif is more abundant in repressed MYT1L targets. Additionally, Manukyan et al. (2018)^13^ reported that for differentially expressed genes (DEGs) with MYT1L motif-containing promoters, there is a negative association between expression and motif copy number when MYT1L is overexpressed. These findings were validated in luciferase assays for a subset of downregulated promoters. However, this contrasts their results showing MYT1L was a strong activator when multiple copies of the motif were present in synthetic reporters^13^. Given these inconsistencies, further exploration of MYT1L targets is needed to understand how and why MYT1L activates or represses in the context of motif abundance across promoters as well as defining which target sequences are most directly dependent on MYT1L levels and thus, may be related to the resulting pathology in MYT1L LoF.

While MYT1L syndrome is clearly caused by haploinsufficiency, it is very unclear how the modest decrease (∼25%-40%) in protein expression levels seen in LoF models leads to pathology. Haploinsufficiency for TFs in general is hypothesized to be a direct result of non-linear responses to gene dosage deficiencies^24–26^. Some models of transcription suggest that such non-linear responses may be due to underlying physical or functional homo- and/or heterotypic interaction of their products and that stoichiometric balance is essential for optimal function^25,27^. Therefore, characterization of how different concentrations of MYT1L protein interact with target sequences is important for understanding LoF phenotypes. So far, RNA-seq has provided valuable information regarding overall transcriptional effects in MYT1L haploinsufficiency^1,2,4,9^, revealing a mix of direct and indirect effects. Parallel protein-DNA interaction assays (chromatin immunoprecipitation followed by sequencing, ChIP-seq; and Cleavage Under Targets & Release Using Nuclease, CUT&RUN) have identified which gene promoters are directly bound by MYT1L. However, to define the direct functions of MYT1L and deeply understand its concentration dependence, we need a reduced system to assess promoter activity without the confound of complex indirect effects found in iPSCs^12^ and developing mouse brain^3,4,23,28,29^. Reporter assays enable this isolation of direct effects, yet the limited number of sequences reviewed above^13,14^ are not sufficient for fitting comprehensive models of transcription that could explain the functional haploinsufficiency of MYT1L. What is needed is a systematic evaluation of hundreds of MYT1L-bound sequences in parallel, with systematic variation of binding sites, conducted with titrated levels of MYT1L expression modeling MYT1L haploinsufficiency.

Therefore, we have implemented massively parallel reporter assays (MPRAs) to interrogate thousands of MYT1L-bound regulatory elements in a single, multiplexed assay. Derived from ∼200 known MYT1L-bound promoters with up to 6 motifs, we first assessed the impact of presence and absence of wildtype MYT1L (MYT1L^WT^) on each target and then identify dose dependencies within repressed and activated MYT1L promoters. In parallel, we systematically disrupted all combinations of MYT1L motifs and measured expression in the context of carefully controlled MYT1L protein levels. We found that the largest change in MPRA expression occurs between baseline and lowest MYT1L condition, with only a subset showing further dose-responsivity. From Hill modeling of MYT1L^WT^ dose-responsive elements, we observed differences in the amount of MYT1L needed for saturating repressed and activated elements. Parallel assessment of the MYT1L^G527R^ missense variant revealed a significant impact on repressive function and dysregulated activation compared to MYT1L^WT^. Together, these findings establish a quantitative framework for MYT1L-mediated gene regulation, define the dose-dependent dynamics of target promoters, and demonstrate how the pathogenic the MYT1L^G527R^ variant selectively impairs repressive function while dysregulating activation.

## Results

### CUT&RUN peaks are enriched for core MYT1L motif in vivo

To identify loci directly bound by MYT1L, we reanalyzed publicly available binding data from adult mouse brain tissue^23^. Compared to unbound open chromatin (ATAC-seq peaks) from age matched tissue, we observed an enrichment of the 5 nt core AAGTT motif in MYT1L-bound CUT&RUN peaks. Further, we saw increasing CUT&RUN peak enrichment associated with increasing motif number (**Figure 1A**). We also found that the probability of MYT1L-binding correlates with increasing the copy number of the core MYT1L motif (**Figure 1B-C**). Additionally, we observed that significant CUT&RUN peaks (q ≤ 0.05) containing at least one copy of the core motif (82% of peaks) have a significantly higher peak score compared to CUT&RUN peaks without a copy of the core motif (18% of peaks; **Figure 1D**), and the entire distribution is shifted upward (**Figure 1E**). Thus, *in vivo* binding data for MYT1L suggests that MYT1L binding probability is substantially influenced by presence and number of MYT1L motifs.

**Figure 1:**
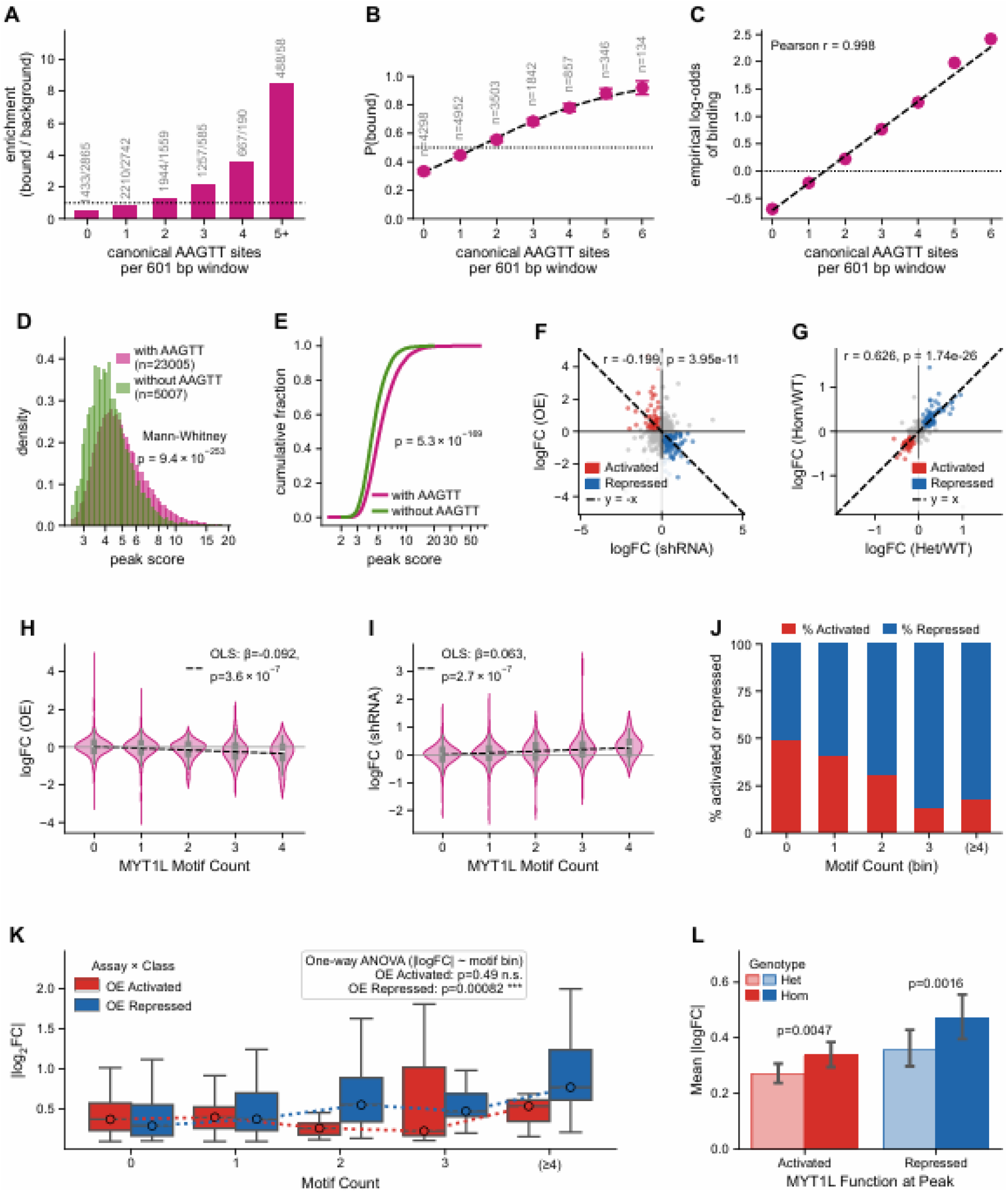
MYT1L binding scales with core motif number, and motif number at bound promoters predicts the direction and magnitude of MYT1L-dependent expression. **(A)** Bound-peak enrichment (see methods) by motif count. Dotted line at 1. **(B)** Fraction of windows that are bound, P(bound) = bound_n_ / (bound_n_ + unbound_n_), by number of core motifs, ± Wald 95% CI. Red curve, logistic fit from C. Dotted line, the 0.5 baseline set by the 1:1 bound:unbound sampling (see methods). **(C)** Empirical log-odds of binding, ln(bound/unbound), per site-count bin, per-site odds ratio 1.65. **(D, E)** MACS2-derived CUT&RUN peak score distributions as (D) Density histograms; two-sided Mann–Whitney test and **(E)** Empirical cumulative distribution functions; two-sample Kolmogorov–Smirnov test. **(F)** *In vitro* OE versus shRNA log_2_FC at bound promoters with targets concordantly activated by MYT1L (red; shRNA log_2_FC < −0.1, OE log_2_FC > 0.1, *n* = 156), and concordantly repressed targets (blue; shRNA log_2_FC > 0.1, OE log_2_FC < −0.1, *n* = 226). **(G)** *In vivo* log_2_FC in E14 *Myt1l* heterozygous (Het/WT) versus homozygous (Hom/WT) mutants for 231 genes with MYT1L-bound promoters. Concordantly activated targets are decreased in both genotypes (log_2_FC < −0.1, red, *n* = 49), concordantly repressed targets are increased in both (log_2_FC > 0.1, blue, *n* = 79), and the rest are grey (−0.1 < log_2_FC > 0.1, *n* = 103). **(H, I)** log_2_FC after Myt1l overexpression (H) or knockdown (I) by promoter motif count (0–4 motifs, *n* = 556, 313, 125, 52 and 24; the 13 promoters with > 4 motifs are omitted). Violins show the distributions, with inner box plots. Red line, bin medians; dashed line, ordinary least-squares fit. **(J)** Percentage of activator (red) and repressor (blue) targets among the 382 classified promoters in each motif-count bin (*n* = 194, 102, 46, 23 and 17 for 0, 1, 2, 3 and ≥ 4 motifs). **(K)** Absolute OE log_2_FC by motif-count bin for activated (red) and repressed (blue) targets. Boxes show the median and interquartile range. Dotted lines connect medians. One-way ANOVA across bins within activated or repressed. The activated bins with 3 and ≥ 4 motifs contain 3 promoters each. **(L)** Mean absolute log_2_FC in E14 Het and Hom mutants for MYT1L-bound genes with genotype FDR < 0.2, classified as activated (*n* = 22) or repressed (*n* = 36) targets as in G. Error bars, 95% bootstrap confidence interval. Het versus Hom within the same genes, two-sided paired Wilcoxon signed-rank test.

### *MYT1L expression levels and motif copy number in MYT1L-bound promoters correspond* to transcript abundance in vitro and in vivo

Genomic binding targets identified from ChIP-seq and CUT&RUN, and transcriptomic response to MYT1L mutation (heterozygote;het, and homozygote;hom), overexpression(OE), and knockdown (shRNA) have each been characterized *in* vitro^1^ and *in vivo*^1,2^, identifying both MYT1L-repressed and MYT1L-activated promoters. However, why these targets transcriptionally respond in such varied manners is unknown. To explore the relationship between binding site abundance and expression changes, we analyzed publicly available data from^1,2,23^. To study the effects of direct MYT1L binding, we focused on MYT1L-bound promoter regions for genes with differential expression in paired RNA-seq data. Firstly, we examined consistently up- and downregulated targets of MYT1L for both datasets (**Figure 1F and 1G**), identifying those genes for which it reliably acts as a repressor (blue points: relatively elevated in shRNA/hets/homs, and decreased in overexpression/wildtype mice) or activator (red dots: relatively decreased in shRNA/hets/homs). Both analyses show robust effects, with larger effect sizes *in vitro* likely due to the homogeneity of the system and the larger magnitude of the manipulation by overexpression.

We then assessed how motif copy number influenced RNA-seq results across all MYT1L-bound promoters in this data. We broadly found that increased motif count is negatively correlated with gene expression when MYT1L is overexpressed (**Figure 1H**) and positively correlated in MYT1L knockdown (**Figure 1I**), both consistent with a predominantly repressive role for MYT1L. From further splitting the genes by repressed and activated (defined from F/G), we saw this relationship is primarily driven by repressed MYT1L-bound promoters; higher motif count promoters tend to be repressed (**Figure 1J**), and repressed promoters have stronger magnitude of response to MYT1L overexpression given more binding sites (**Figure 1K**). However, we did not observe the converse in shRNA data, perhaps due to the smaller magnitude of the manipulation. Conducting parallel analyses *in vivo* from embryonic day 14 (E14) we similarly observed that repressed promoters have larger absolute response magnitude in both heterozygous and homozygous knockouts. We detected a significant difference between genotypes for activated and repressed promoters that supports a transcriptional dose response induced by MYT1L (**Figure 1L**). Collectively, the expression of MYT1L targets responds to both motif count and MYT1L dosage, yet with different rules for activation and repression. However, direct examination of these hypotheses requires a high throughput assay varying MYT1L binding sites as well as MYT1L expression levels across a large number of targets.

### Development and cloning of an MPRA library of MYT1L bound sites

From *in vivo* (E14 and P60) CUT&RUN MYT1L binding data, we selected 594 nts of sequence within 1000 bp upstream of a MYT1L responsive gene from RNAseq for 47, 58, 39, 62, 6, and 2 promoters with 1, 2, 3, 4, 5, and 6 MYT1L binding sites, respectively. Because we were interested in the relationship between binding site copy number and dose response, we systematically designed perturbations for each promoter, producing all possible combinations of intact and perturbed motifs (**Figure 2B**) by disrupting the last 3 nucleotides of the core MYT1L motif (see Methods). The final library contained 6 element types: <u>Unperturbed</u> - native sequences that contain a MYT1L motif (CUT&RUN bound), <u>Partially Perturbed</u> – native sequences with at least 1 motif disruption and at least 1 intact motif, <u>Fully Perturbed</u> - native sequences with complete motif disruption (0-intact), <u>MYT1L-Bound: No Motif</u> - native CUT&RUN-bound sequences that lack a MYT1L motif, <u>Open Chromatin Control</u> - random open chromatin sequences from ATAC-seq data from age-matched CUT&RUN mouse brain data^28^, and <u>Shuffled Controls</u> – single nucleotide shuffled sequences of Unperturbed, MYT1L-Bound: No Motif, and Open Chromatin sequences used as negative controls for normalization and to generate an empirical null distribution (**Figure 2A and Supplemental Table 1).**

**Figure 2:**
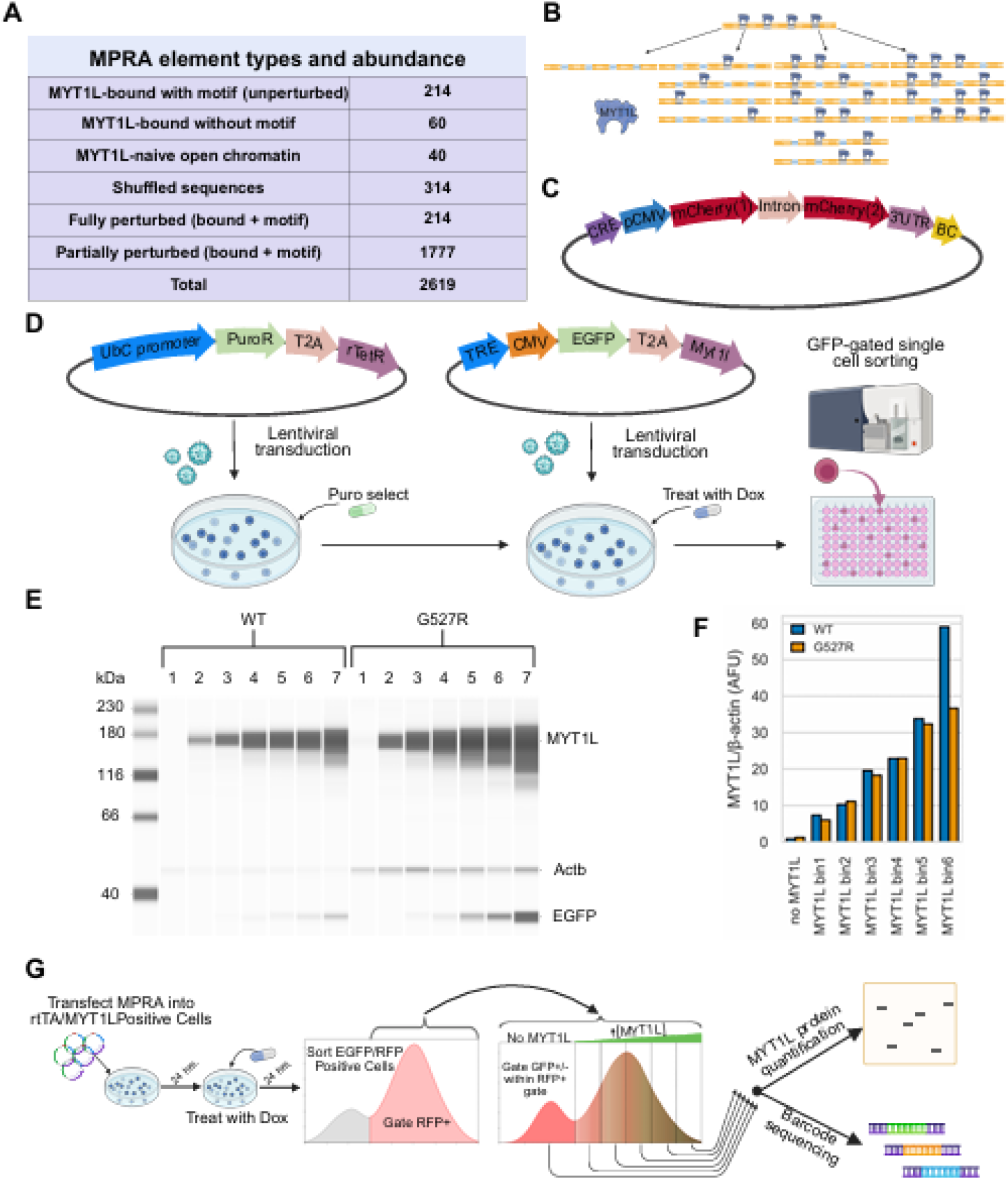
Generation of a perturbation MPRA and inducible MYT1L cell line. (**A**) Table listing MPRA element types and number of elements contained within each. Schematic representation of (**B**) MPRA promoter element perturbation and (**C**) MPRA plasmid library construct. (**D**) Schematic depicting lentiviral transduction of TetOn and MYT1L-containing transgenes followed by clonal cell line generation. (**E**) Electronic Western blot image from Jess Western confirming transgene expression for MYT1L^WT^ and MYT1L^G527R^ in HEK293 cells; n=1, 64sec exposure. (**F**) Quantification of E. (**G**) Schematic representing Sort-Seq experimental design.

Due to the sequence length required to capture all motifs in a majority of sequences, we applied a Hierarchical Multiplexed Pairwise Assembly^30^ (HMPA) approach for cloning this MPRA library of promoters (**Figure S1**). Briefly, each 594nt element was split into an A (311 nt) and B (313 nt) fragments that had a 30nt overlap at the 3’ and 5’ end of the A and B fragments, respectively. The primers at these ends contained Uracil nucleotides for removal by Uracil Specific Excision Reagent (USER) and were blunt-end resected after USER application so that only complementary sequences were exposed. Processed A and B fragments were PCR-stitched to generate fully assembled promoter library inserts. Fully assembled promoters were cloned into a plasmid vector upstream of a truncated CMV enhancer-promoter, mCherry reporter, and random 15 nt 3’ UTR barcodes (BC) (**Figure 2C**). Promoter-BC associations were identified using PacBio long-read sequencing (**Figure S2**). Successful element barcoding resulted in a mean of 130, a median of 42, and 295,041 total barcodes allowing for increased statistical power with repeated measures for each promoter. Thus, we have assembled an extended context MPRA library of 210 of the 214 designed unperturbed MYT1L-bound promoters from responsive genes, with a total of 2276 elements considering perturbations and controls.

### Development of a system to precisely control MYT1L levels

To enable testing the MYT1L dose response of our promoter library, we next generated an HEK293 line (selected for its lack of endogenous MYT1L expression) with a stably integrated doxycycline (dox)-inducible GFP-T2A-MYT1L^WT^ or GFP-T2A-MYT1L^G527R^ transgene (**Figure 2D**). To confirm transgene inducibility upon clonal expansion, we titrated dox across wells and visualized GFP fluorescence as a proxy for MYT1L expression over 48-hours. We observed that GFP/MYT1L expression peaks after 24 hours (**Figure S3A**). Interestingly, there appeared to be a reduction in viability and proliferation at higher dox concentrations. Therefore, we administered a titrated range of dox to independent wells of standard, untransduced HEK293s for 48 hours to generate a concentration kill-curve and maximize dosage to viability trade-off (**Figure S3B**). Next, we repeated the dox titration using up to 250 ng/mL of dox, using FACS for a quantitative readout of GFP intensity. Across the titration, the proportion of GFP-positive cells increases with increasing dox concentration (**Figure S3C**). However, the mean GFP per cell does not change substantially; all concentrations show overlapping distributions of GFP intensities (**Figure S3D**). Thus, it seems that dox increases the probability of the transgene being expressed, but once expressed, does not precisely regulate its levels. Therefore, we investigated an alternative method for capturing a range of MYT1L levels.

Specifically, our observations suggested that a single dose can allow us to leverage the natural variation in transgene expression (**Figure S3D**). Therefore, we developed a Sort-Seq assay that captures discrete fluorescent bins from a broad GFP distribution at a single dox dose, and found each bin also corresponded to a discrete MYT1L level (**Figure 2G**) using a capillary immunoblotting system: Normalizing both GFP and MYT1L to the ACTB loading control confirms MYT1L levels increase with increasing GFP intensity (**Figure 2E-F and S4**). Thus, we established a system for systematically varying MYT1L levels across a ∼3-fold range.

We optimized this system for both the MYT1L^WT^ and MYT1L^G527R^ proteins. Direct comparisons of their MYT1L/ACTB levels (**Figure 2G)**, indicate that across the first five bins, the levels of the mutant and wildtype proteins are comparable, indicating it is reasonable to compare their molecular consequences in our subsequent analyses. However, we also analyzed the ratio of MYT1L to GFP for each, which should give some indication of the relative protein stability of the MYT1L variant. As expected, MYT1L^WT^ protein level exhibited a relatively steady ratio to GFP levels across all bins, as they are expected to be produced from the same transcript at equimolar concentrations. However, MYT1L^G527R^ shows an intriguing relationship where the MYT1L/GFP ratio is highest at low MYT1L concentration and decreases thereafter (**Figure S4F-G**). This suggests that the protein is destabilized as its relative concentration increases. While we can understand if MYT1L^G527R^ is a Gain- or Loss-of-Function (GoF, LoF) at a molecular level across most sorted conditions (excluding MYT1L bin 6), any understanding of clinical GoF or LoF phenotype is further dependent on how and if the missense mutation affects endogenous protein production and stability.

### MYT1L-bound promoters are both activated and repressed

To understand the response of our MPRA library in the presence of increasing concentrations of MYT1L, we transfected the MPRA plasmid library into our MYT1L-inducible HEK293 lines, then induced MYT1L 24 hours after transfection, and again FACS-sorted cells into 7 bins of MYT1L expression (**Figure 2K**). We extracted RNA from each bin, reverse transcribed, and sequenced amplicons for BC quantification. Expression was defined as the log2-fold change of RNA BC counts compared to input plasmid DNA BC counts, and the mean of shuffled elements was used to normalize across the bins. After normalization, elements were classified as either activated or repressed by comparing expression against the mean of the shuffled distribution in each bin (**Figure 3A-C, 4A-C**). While we find both activated and repressed elements, we first noticed that even with no MYT1L protein (hereafter referred to as baseline), most genomically derived elements are expressed below shuffled controls (**Figure 3A-C**). This bias also holds in every MYT1L positive bin (**Figure 3D-F**). Thus, both MYT1L-bound promoters and MYT1L-unbound open chromatin regions from neurons tend to be repressed in HEK293 cells.

**Figure 3.**
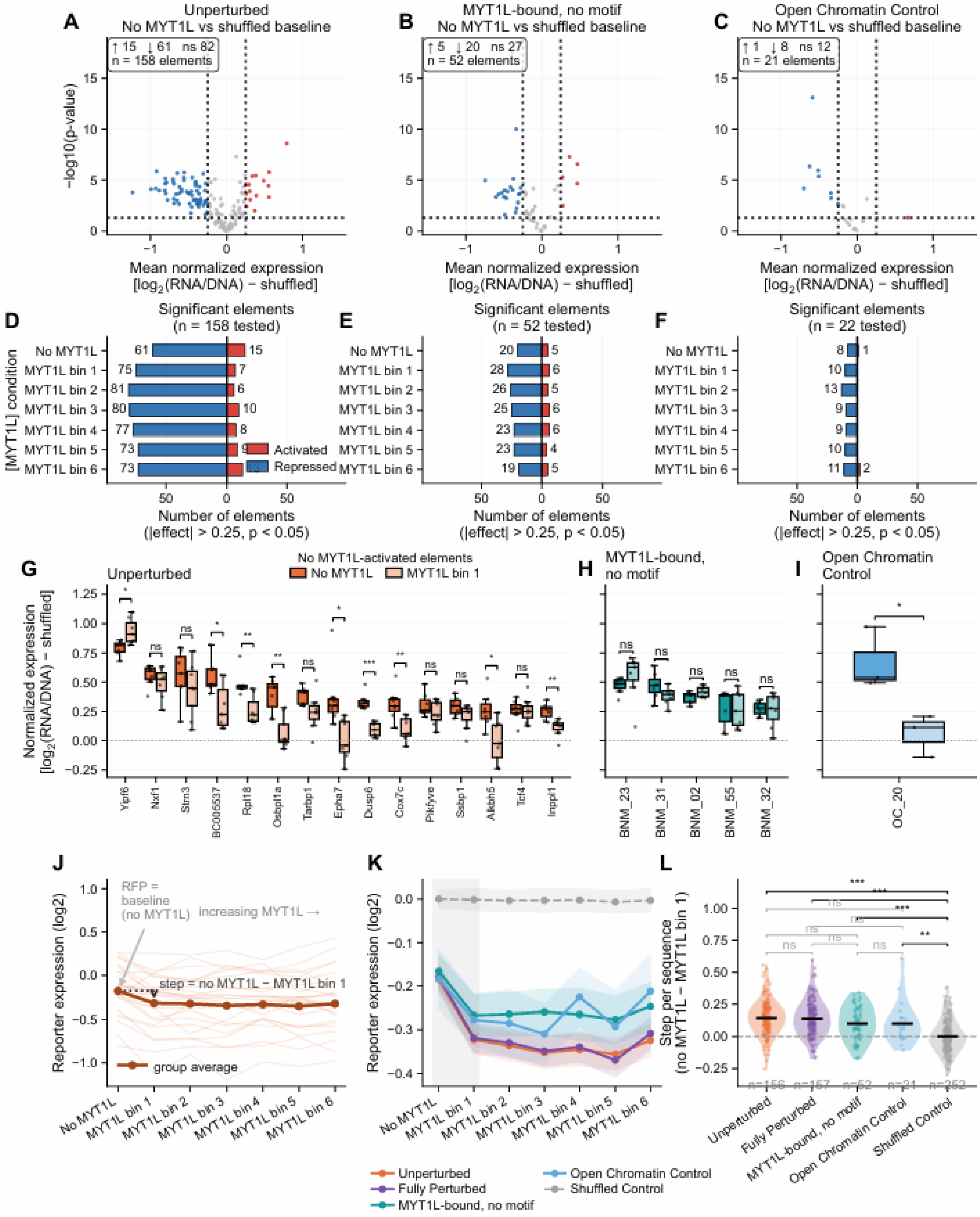
Response of genomically derived elements to increasing MYT1L^WT^ protein. Volcano plots comparing each element’s expression to the shuffled-control at baseline for (**A**) Unperturbed, (**B**) MYT1L-Bound: No Motif, and (**C**) Open Chromatin Control elements; y-axis, -log10 p from a Welch’s t-test. Red, activated (mean > 0.25 and p < 0.05); blue, repressed (mean < −0.25 and p < 0.05); grey, not significant. (**D-F**) Number of activated and repressed elements in each condition, using the criteria in A-C. (**G-I**) Expression at baseline and MYT1L bin 1 for every element significantly activated at baseline (red points in A-C). Boxes, median and IQR; points are replicates; two-sample Welch’s t-test, unadjusted p (*p < 0.05, **p < 0.01**, \*\***\*p < 0.001; ns, not significant). (**J**) Expression for 25 randomly chosen Unperturbed elements (thin lines; replicate means) and the Unperturbed group mean (red). The arrow marks the Step change from baseline to MYT1L bin 1. (**K**) Mean expression (± SEM, shaded) of each sequence type in each condition. (**L**) Step size for each element, by sequence type. Violins, distribution; dots, elements; black bars, means; dashed line, no change. One-way ANOVA (p = 5 × 10^−30^) followed by Tukey HSD. Black brackets, significant (*p < 0.05, **p < 0.01**, \*\***\*p < 0.001); grey brackets, not significant.

Further, since MYT1L is most often observed to be a repressor *in vivo*, we expected that, as MYT1L^WT^ concentration increases, even more elements would be repressed. Indeed, even at the lowest MYT1L dosage, half of the Unperturbed elements that are activated become significantly downregulated compared to baseline (**Figure 3G**). In contrast, 0/4 MYT1L-Bound: No Motif elements active at baseline became repressed (**Figure 3H**), while 1/1 Open Chromatin Control element active at baseline became repressed (**Figure 3I**). Thus, consistent with prior hypotheses, MYT1L acts most often as a repressor at affected targets.

In response to the MYT1L^G527R^ variant, we saw, compared to shuffled elements, that more Unperturbed elements are significantly activated at baseline than in MYT1L^WT^ and fewer are repressed, suggesting some clonal differences. Yet, repression still dominates once MYT1L is expressed (**Figure 4A and 4D**), with largely similar results for MYT1L-Bound: No Motif, and Open Chromatin elements (**Figure 4B-C and 4E-F**). Contrary to MYT1L^WT^, most of the significantly activated elements across all three element types are significantly decreased by the MYT1L^G527R^ variant when comparing baseline to the first MYT1L positive bin (**Figure 4G-I**). While baseline clonal differences limit direct comparison of discrete conditions between MYT1L^WT^ and MYT1L^G527R^, these results show MYT1L^G527R^ retains repressive function at this low dose, and indeed, is potentially more repressive than MYT1L^WT^.

**Figure 4.**
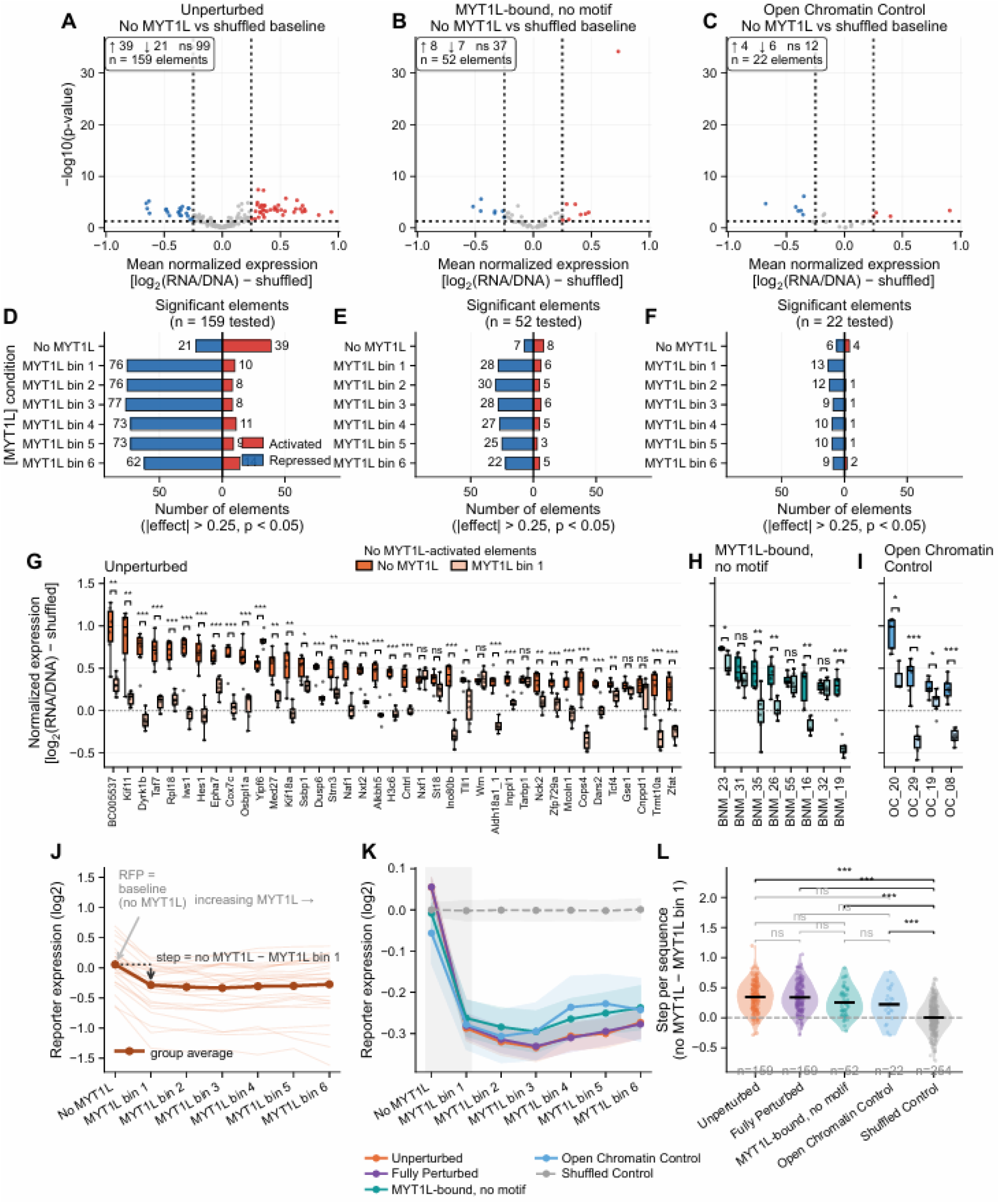
Response of genomically derived elements to increasing MYT1L^G527R^ protein. *All figure panels **A-K** are as described in* Figure 3. (**L**) *also as described in* Figure 3. One-way ANOVA (p = 4 × 10^−52^).

### Most effects of MYT1L are saturated at the lowest dose

Next, we examined the average expression for five of the six element types (Partially Perturbed excluded). Firstly, all types exhibit the largest magnitude of change from baseline to the first MYT1L positive bin, hereby referred to as the Step (**Figure 3J-K and 4J-K**). In this context, the Step defines the transcriptional response in our MPRA at the lowest dose of MYT1L and is used to identify the sensitivity of MPRA element transcriptional change at that lowest dose. For the genomically derived types, the Step was about 2-fold larger in MYT1L^G527R^ compared to MYT1L^WT^. Furthermore, all classes derived from genomic sequence were expressed below the shuffled reference across the GFP-sorted bins (**Figure 3K and 4K**), and every genomically derived type had a larger Step than the Shuffled Control (**Figure 3L and Figure 4L**). Additionally, this difference was observed in nearly all comparisons within a discrete MYT1L-positive bin for both MYT1L^WT^ and MYT1L^G527R^ (**Figure S6**). Unperturbed elements had the largest Step and Open Chromatin Control elements the smallest, with other element types intermediate. However, all intermediate differences were not significant in the Step or within any discrete MYT1L positive bins (**Figure 3L, 4L, and S6**). Notably, perturbing every canonical motif did not reduce the Step: Unperturbed vs Fully Perturbed shows no difference for either MYT1L^WT^ or MYT1L^G527R^. Thus, most of the MYT1L-dependent repression at the lowest dose does not require recognition of the canonical motif.

To confirm this global response at the lowest MYT1L level is attributable to MYT1L biology and not a technical artifact, we 1) sequenced extracted DNA from sorted populations to confirm the library was transfected equally into all bins and 2) generated a HEK293 line with an inducible GFP transgene without MYT1L to confirm that the presence of MYT1L is required to broadly suppress expression from the mCherry positive MPRA library. The first experiments showed equal library representation across sorted bins, as all correlate equally well to plasmid DNA (**Figure S5A-C**). From the second experiment, FACS analysis of the GFP-only line post MPRA transfections shows that MPRA library expression is consistent across mCherry only (no transgene expression) and dual positive (mCherry and GFP; transgene and MPRA library expression) cells. Contrarily, we see that the GFP-MYT1L lines exhibit a global reduction in mCherry signal in the dual positive population compared the population expressing only mCherry (**Figure S5D**). Therefore, the large, global change between baseline and the lowest MYT1L condition is driven by MYT1L protein.

Next, because the change in MPRA expression due to MYT1L was often saturated at the lowest MYT1L dose, we investigated categories of responsiveness in the Unperturbed elements. Specifically, Unperturbed elements were categorized as either Nonresponsive (NR) - lacking a response across all conditions, Responsive, Immediate Saturation (RIS) - change from baseline to first MYT1L positive condition with immediate saturation (not RL; Kruskal-Wallis p < 0.1 across all seven conditions, with Dunn’s post hoc p < 0.1 between the baseline condition and the first MYT1L positive bin), or Responsive, Late Saturation (RLS) - showing significant bin-to-bin variation across the remaining MYT1L doses (Kruskal-Wallis p < 0.1 across the six MYT1L positive conditions). Each classified Unperturbed element was carried forward together with its corresponding perturbed elements, and NR elements were excluded from further comparisons. Of 168 MYT1L^WT^ Unperturbed elements, 39 were RLS, 42 RIS, and 87 NR. In MYT1L^WT^, RIS and RLS had similar Steps, and both changed more than shuffled controls (**Figure 5A**). When we compared expression in the baseline condition to the first MYT1L positive bin, nearly all RIS and most RLS elements were repressed once MYT1L was present (**Figure 5B**). Thus, in MYT1L^WT^, the type of response (RIS vs. RLS) is not associated with the average direction of the response at the lowest dose.

**Figure 5.**
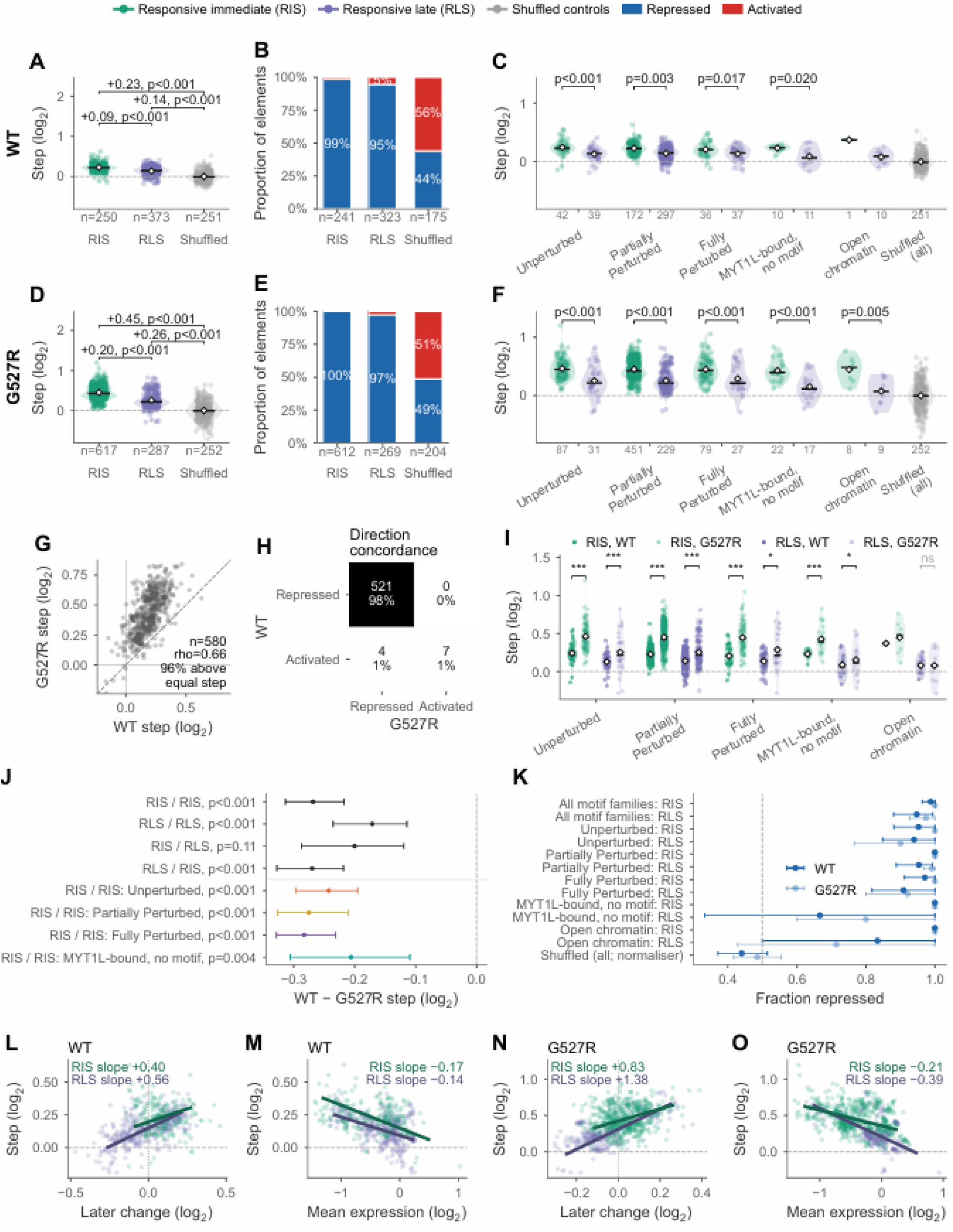
MYT1L-responsive elements change most between baseline and the lowest MYT1L dose, and G527R is more strongly repressive at most elements. (**A**, **D**) Step for each RIS and RLS element (Unperturbed, Partially Perturbed and Fully Perturbed) and each Shuffled Control. Violins, distribution; dots, elements; black bars, medians; diamonds, means; n elements and families are given below each group. Brackets give the difference in mean Step, grey brackets, not significant. (**B**, **E**) Proportion of elements repressed or activated by MYT1L^WT^ in B and MYT1L^G527R^ in E. (**C**, **F**) Step by element type for RIS and RLS elements, with all Shuffled Controls for reference. Brackets compare RIS and RLS within each element type; grey brackets, not significant. (**G**) Step in MYT1L^WT^ (x-axis) and MYT1L^G527R^ (y-axis) for all responsive elements; dashed line, equal Step; ρ, Spearman correlation. (**H**) Direction of the Step in MYT1L^WT^ (rows) and MYT1L^G527R^ (columns) for elements responsive with a reproducible direction in both MYT1L^WT^ and MYT1L^G527R^. (**I**) Step by element type in RIS and RLS elements for MYT1L^WT^ and MYT1L^G527R^. Brackets compare MYT1L^WT^ and MYT1L^G527R^ using GEE clustered by Unperturbed family; * p < 0.05, ** p < 0.01, *** p < 0.001. (**J**) Paired difference in Step (MYT1L^WT^ minus MYT1L^G527R^) for elements responsive in both. Points, means; bars, 95% confidence intervals; p, Wilcoxon signed-rank test on per-Unperturbed family mean differences. (**K**) Fraction of elements repressed in MYT1L^WT^ and MYT1L^G527R^ for each element type and response type and for the Shuffled Controls. Bars, 95% confidence intervals. (**L**, **N**) Step versus the later change in expression, MYT1L bin 1 minus the mean of MYT1L bins 4-6; lines are least-squares fits on element family means. (**M**, **O**) Step versus mean expression across MYT1L bins 1-6; lines as in L, N. p, test of the slope in least-squares regression of family-mean Step on the family-mean x-variable (t-test, n − 2 degrees of freedom). Later change: MYT1L^WT^ RLS p = 5 × 10^−10^, MYT1L^WT^ RIS p = 0.09, MYT1L^G527R^ RLS p = 7 × 10^−8^, MYT1L^G527R^ RIS p = 8 × 10^−5^. Expression level: MYT1L^WT^ RLS p = 0.002, MYT1L^WT^ RIS p = 1 × 10^−6^, MYT1L^G527R^ RLS p = 8 × 10^−5^, MYT1L^G527R^ RIS p = 3 × 10^−6^.

In contrast, in the MYT1L^G527R^ variant, 87 of 169 Unperturbed elements were RIS, 31 RLS, and 51 NR. Further, RIS elements had a Step about 1.5 times that of RLS elements (**Figure 5D**) as well as a different response shape in MYT1L positive bins. Specifically, MYT1L^G527R^ RIS elements dropped sharply into the first MYT1L positive bin and stayed flat across the remaining bins (consistent with their definition as immediately saturating), whereas average MYT1L^G527R^ RLS element expression dropped across the Step and then returned toward baseline as MYT1L levels increased (**Figure S8B**). Similar to MYT1L^WT^ responses, comparison of expression in the baseline condition to the first MYT1L positive bin in MYT1L^G527R^ shows that nearly all responsive elements are repressed once MYT1L is present (**Figure 5E**). Thus, for MYT1L^G527R^, low dose saturation and the shape of the response at higher MYT1L levels are the main features that separate RIS and RLS elements.

We then examined whether element type explained the Step. In MYT1L^WT^, RIS elements had larger Steps than RLS elements among all element types except Open Chromatin elements (**Figure 5C**). In MYT1L^G527R^, RIS and RLS Steps differed among all element types including Open Chromatin (**Figure 5F**). Across all element types within the RIS classification, the MYT1L^G527R^ variant appears to have a much stronger and saturating repressive effect across most library elements compared to MYT1L^WT^. Therefore, changes in RIS elements largely differentiates MYT1L^WT^ and MYT1L^G527R^ at the Step, suggesting a potential repressive GoF effect in the missense variant.

### Activation is limited at the lowest dose

Because a small fraction of elements was higher in the first MYT1L positive bin than in the baseline condition, we next asked whether these represent true activation by MYT1L. To confidently separate biological changes from measurement variance, we tested RIS and RLS elements within each element type to determine if it was significantly activated or repressed by MYT1L. We saw that activation at the Step was extremely rare (**Figure S7**). Only 5 RLS elements in both MYT1L^WT^ and MYT1L^G527R^ were significantly activated (**Figure S7**). Among repressed elements, we observed a significant enrichment for MYT1L^G527R^ RIS compared to RLS across MYT1L-bound element types, but this enrichment was present in MYT1L^WT^ for only Unperturbed elements (**Figure S7**). Interestingly, when splitting RLS elements by direction at the Step, disregarding significance, we see that elements that have an upward expression trajectory at the Step continue to increase expression across higher MYT1L doses (**Figure S8**). Further, when examining element expression changes from baseline to MYT1L bin 5 (maximum MYT1L dose where MYT1L^WT^ and MYT1L^G527R^ concentrations are similar; **Figure 2E-F**), we observed that, while still proportionally low, activation is apparent only in RLS elements (**Figure S9**). Thus, at the lowest MYT1L dose, the response of MYT1L-responsive elements is predominantly repressive, and activation is rare at this dose. Collectively, this suggests that 1) repressed targets of MYT1L are particularly sensitive to lower doses of MYT1L and 2) that activation responses require higher MYT1L levels.

### MYT1L^G527R^ produces a larger Step than MYT1L^WT^ in responsive elements

Because RIS and RLS Steps differed across element types in both MYT1L^G527R^ and MYT1L^WT^, we directly compared the Step between MYT1L^WT^ and MYT1L^G527R^. Response types overlapped only partly between MYT1L proteins (32 Unperturbed elements were RIS and 16 RLS in both), but per-element Steps were correlated between MYT1L^WT^ and MYT1L^G527R^ for elements responsive in both, regardless of response type, and nearly all elements were more strongly repressed by MYT1L^G527R^ (**Figure 5G**). Further splitting elements by response type reproduces this observation, whether or not their response type matched (**Figure S10**). Comparing RIS and RLS classification across MYT1L proteins and MPRA element types, MYT1L^G527R^ Steps were larger in every motif-containing element type and in MYT1L-Bound: No Motif elements, but not in the small number of Open Chromatin controls (**Figure 5I**), and the MYT1L^WT^ versus MYT1L^G527R^ difference was of similar size in RIS and RLS elements. Pairing the same elements across MYT1L proteins gave the same result: among elements that were RIS or RLS in both, the Step was larger in MYT1L^G527R^ compared to MYT1L^WT^ (**Figure 5J**). The direction of the Step was conserved such that both MYT1L proteins repressed nearly all RIS and RLS elements (**Figure 5K**), and 98% of elements responsive in both MYT1L^WT^ and MYT1L^G527R^ exhibited concordant direction of effect (**Figure 5H**). Thus, MYT1L^G527R^ increases the size of the lowest-dose Step across element types and response types without changing their direction of effect, consistent with a GoF phenotype.

### *The lowest-dose Step predicts later responses and tracks expression in the MYT1L* positive bins

We next asked which features of an element predict the size of its Step. Firstly, we wanted to see if basal expression could predict the size of the Step. For MYT1L^WT^ responses, expression in the baseline condition had no relation to Step magnitude in RLS elements and was negatively associated in RIS elements (**Figure S11A**). Similar to MYT1L^WT^, MYT1L^G527R^ RIS Steps were not associated with basal expression, whereas RLS Step magnitudes increased with basal expression (**Figure S11C**). We then asked whether the Step predicts how an element changes at higher MYT1L levels, measured as the change from the first MYT1L positive bin to the mean of bins 4–6 (positive values indicate further repression after the Step, negative values indicate activation after the Step). In both MYT1L^WT^ and MYT1L^G527R^, RLS elements with larger Steps exhibited sustained repression at higher MYT1L levels, whereas RLS elements with small Steps had larger magnitudes of later change and tended to be activated after the Step (**Figure 5L and 5N**). However, these effects are more than two-fold stronger in MYT1L^G527R^ compared to MYT1L^WT^. MYT1L^WT^ RIS elements changed little after the Step regardless of Step size, all of which are consistent with RIS and RLS classification. Also consistent with the observation that RLS elements require more MYT1L and change more across MYT1L positive bins, a larger MYT1L^WT^ Step was positively associated with total range of expression across the MYT1L positive bins in RIS elements and negatively associated in RLS elements (**Figure S11B**). As in MYT1L^WT^, the MYT1L^G527R^ Step had minimal association with the range of expression across the MYT1L positive bins for RIS elements but was observed to be positively correlated for RLS elements (**Figure S11C**). Finally, in both MYT1L^WT^ and MYT1L^G527R^, the size of the Step marginally depended on average expression after the initial Step. Specifically, elements with the lowest mean expression across the six MYT1L positive bins showed the largest drop into the first MYT1L positive bin, while elements with higher mean expression changed very little at the Step. In MYT1L^WT^, the Step decreased with expression level at a similar rate in RIS and RLS elements (**Figure 5M**). In MYT1L^G527R^, the Step also decreased with expression level, more steeply in RLS than in RIS elements (**Figure 5O**). In both MYT1L^WT^ and MYT1L^G527R^, the direction and magnitude of the Step largely reflects an element’s expression across MYT1L positive conditions with a more dramatic and stronger effect in the missense variant. Thus, these results are consistent with a potential GoF in the MYT1L^G527R^ variant.

### *The MYT1L^G527R^ MYT1L missense variant results in loss of repression at higher MYT1L* doses

Next, we wanted to more comprehensively examine the relationship between MYT1L dose and number of binding sites in a promoter. Using only the RLS elements, we fit individual elements to a 4-parameter Hill model (minimum, basal response - E_Basal_, maximum, saturating response - E_Max_, half-maximal effective concentration - EC_50_, rate of change in response - Hill coefficient (n)), which is capable of modeling both activated and repressed elements to provide estimates of biophysical parameters^31–36^ (**Figure S12**).

We first sought to evaluate the MYT1L^G527R^ missense variant and how it might function differently than MYT1L^WT^ protein. Upon filtering elements to RLS for both MYT1L^WT^ and MYT1L^G527R^ lines, we see that the MYT1L^WT^ data retained more RLS elements than MYT1L^G527R^ (MYT1L^WT^: 453 vs. MYT1L^G527R^: 359). After fitting elements from both RLS datasets to a Hill model, the R² distributions differed significantly in the upper range (**Figure 6B)**, with MYT1L^WT^ reaching higher maximum fit quality, and 35.8% and 37.5% of MYT1L^WT^ and MYT1L^G527R^ fits passed a filter of (R^2^ > 0.3), respectively (**Figure 6A-C**). Hill fits for Unperturbed elements present in both MYT1L^WT^ and MYT1L^G527R^ RIS sets regardless of filtering criteria can be found in Supplemental Figure 13. Interestingly, only 4 RLS elements passing the fit threshold are repressed by the MYT1L^G527R^ variant. These results suggest that there is a dysregulated dose response in the MYT1L^G527R^ variant with near complete loss of additional repression across increasing MYT1L levels. This is likely linked to the dramatic repressive response from baseline to the lowest MYT1L condition resulting in a disproportionate number of saturated targets at low MYT1L concentrations.

**Figure 6.**
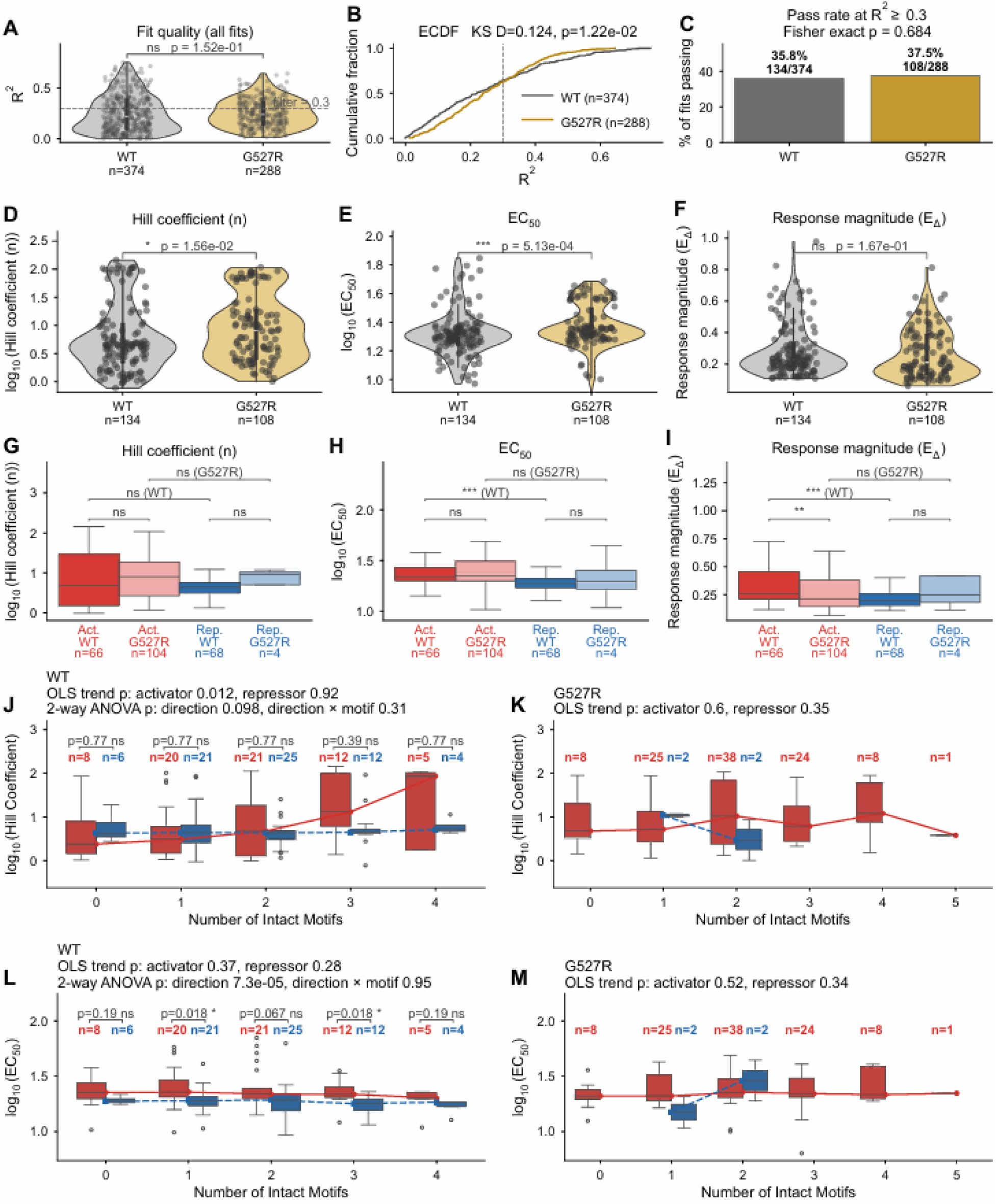
Hill dose-response parameters of MYT1L-responsive elements in MYT1L^WT^ **and** MYT1L^G527R^**. (A-C)** Fit quality, all fits (unfiltered). **(A)** Distribution of R² per MYT1L protein. Points are individual elements; the dashed line is the R² ≥ 0.3 inclusion threshold applied in G–M. Bracket: two-sided Mann-Whitney U test. (B) Cumulative distribution of R² (two-sample Kolmogorov-Smirnov test). **(C)** Percentage of fits passing R² ≥ 0.3 (WT 163/453, 36.0%; MYT1L^G527R^ 107/359, 29.8%; Fisher’s exact test). **(D-F)** Fitted parameters by genotype, all elements passing R² ≥ 0.3. **(D)** log10 Hill coefficient, **(E)** log_10_ EC_50_, **(F)** E_Δ. The inner box marks the median and interquartile range, and points are individual elements. Brackets: two-sided Mann-Whitney U test, unadjusted. Activator and repressor fitted parameters comparing MYT1L^WT^ and MYT1L^G527R^ for **(G)** log10 Hill coefficient, **(H)** log10 EC_50_ and **(I)** E_Δ. Box color shows direction (activator red, repressor blue) and shade shows MYT1L^WT^: dark and MYT1L^G527R^: light. Boxes show the median and interquartile range, with whiskers to 1.5× IQR; outliers are not drawn. Numbers under each box are n. Lower brackets compare MYT1L^WT^ with MYT1L^G527R^ within each direction. Upper brackets compare activators with repressors within each MYT1L protein. All tests are two-sided Mann-Whitney U, with Benjamini-Hochberg FDR correction across the 12 tests in **G–I**. **(J–M)** Fitted parameters by number of intact MYT1L motifs. **(J, K)** log10 Hill coefficient and **(L, M)** log10 EC_50_ for MYT1L^WT^ **(J, L)** and MYT1L^G527R^ **(K, M)**, plotted against the number of intact MYT1L motifs in each element and split by direction. Boxes show the median and interquartile range, with whiskers to 1.5× IQR and outliers as open circles. Lines connect per-group medians (activators solid, repressors dashed), and n per group is shown above. Text above each panel displays p-values labelled “Linear trend (Up)” and “Linear trend (Down)” (OLS) test for a linear trend with motif number (OLS regression of parameter ∼ motif_count), computed separately for activators and repressors. In **(J)** and **(L)** (WT), brackets compare activators with repressors within each motif count bin (two-sided Mann-Whitney U, Benjamini-Hochberg adjusted across the bins of that panel; n/a, fewer than three elements in a group). Text above each panel gives a two-way ANOVA of the plotted parameter (log10 EC_50_ in M, log10 Hill coefficient in **O**) on direction, motif count and their interaction (“2-way dir.” and “2-way dir.xmotif”). * p < 0.05, ** p < 0.01, *** p < 0.001; ns, not significant. All panels use all elements passing R² ≥ 0.3 unless otherwise stated.

### Activated sequences require higher concentrations of MYT1L for saturation

Evaluation of fitted Hill coefficients provides a metric of response sensitivity across MYT1L doses. Firstly, we hypothesized that Hill coefficients would be reduced in the variant compared to MYT1L^WT^ due to potential dysregulation of protein-DNA contact from the point mutation, but instead, we observed larger Hill coefficients in the missense variant (**Figure 6D**). Given a wide distribution of values, we split Hill coefficients by assigning the direction of change in the dose-response. Since we previously saw a steep, downward change at the Step, we hypothesized this effect would be reproduced in our modeling such that repressed elements would change rapidly rather than gradually across conditions represented by large Hill coefficients. However, we observed no significant difference in Hill coefficients between activated and repressed elements within or across MYT1L proteins (**Figure 6G**). However, we wanted to explore the observed variability within this parameter distribution. Therefore, we binned parameter values by motif count in the element for both activated and repressed sequences. We hypothesized that the rate of change in dose response would increase with an increase in available binding sites as indicated by increasing Hill coefficients. Activated elements significantly increase fitted Hill coefficient values across motif bins in MYT1L^WT^ but not in MYT1L^G527R^. However, this relationship does not exist in repressed elements across motif bins (**Figure 6J-K**). Contrary to the Step, this data suggest that a dramatic threshold response may exist for activated elements across the MYT1L positive conditions in our assay in response to MYT1L^WT^, whereas repressed elements with variable motif counts appear to have a consistent rate of change across MYT1L doses with a loss of both observations in MYT1L^G527R^.

The same evaluation performed for Hill coefficients was done for the EC_50_ parameter. While we see a small but significant increase in EC_50_ values between MYT1L^G527R^ and MYT1L^WT^ (**Figure 6E**), this difference is almost entirely influenced by MYT1L^G527R^ activated sequences since only 4 repressed elements are represented in the fitted MYT1L^G527R^ data. Upon splitting activated and repressed sequences, we observed a significant difference in EC_50_ values between MYT1L^WT^ activated and repressed elements but no difference between activated sequences in MYT1L^WT^ and MYT1L^G527R^ (**Figure 6H**). Lastly, we hypothesized that EC_50_ values would increase in elements when progressively more MYT1L binding sites were perturbed, indicating a requirement for more MYT1L protein to saturate sequences with fewer binding sites. While there was no significant interaction between motif count and EC_50_ for either MYT1L protein (**Figure 6L-M**), MYT1L^WT^ repressed elements had significantly lower EC_50_ values than activated elements at most motifs counts (**Figure 6L**). Thus, repressed elements are more sensitive to low MYT1L concentration compared to activated elements, but this sensitivity is independent of canonical motif abundance.

Finally, we expected reduced effect sizes in the missense variant. At a global level of all fitted elements passing QC filters, there is no difference between MYT1L^WT^ and MYT1L^G527R^ (**Figure 6F**). However, the response magnitudes of activated elements are significantly lower in MYT1L^G527R^ compared to MYT1L^WT^ responses, and MYT1L^WT^ activated sequences have a larger effect size compared the MYT1L^WT^ repressed elements (**Figure 6I**). This difference holds between activated and repressed elements with one motif in response to MYT1L^WT^, and interestingly, there is a significant downward trend associated with motif count in sequences activated by MYT1L^WT^ (**Figure S14**). In summary, these data suggest that, at higher levels of MYT1L beyond the Step, the MYT1L^G527R^ variant results in loss of additional repression and reduced expression magnitude in activated targets.

## Discussion

Ultimately, our data show that while some activation occurs at higher MYT1L doses, the primary response of repression is disproportionately represented at the lowest dose tested. In both MYT1L^WT^ and the MYT1L^G527R^ variant, we observed that the change in MPRA expression from baseline to the lowest dose results in the largest magnitude of change across all conditions tested here (**Figure 3K and 4K**). We also saw that this low dose repression is independent of canonical MYT1L motif abundance since Fully Perturbed elements did not differ from Unperturbed (**Figure 3L and 4L**). Also, we did not observe any difference in Hill coefficients between activated and repressed elements, but we did see significant interaction with motif count for sequences activated by MYT1L^WT^ (**Figure 6G and 6J**). Lastly, our hypothesis that repressed elements tend to have larger magnitudes with more binding sites is not supported in this data, and interestingly, we saw that RLS activated elements have larger magnitudes of change across higher MYT1L levels (**Figure 6I**). Finally, Hill modeling of MYT1L^G527R^ data lacks repressed elements at MYT1L positive conditions, likely due to increased saturation at the lowest dose, and this missense variant results in lower activation magnitude compared to MYT1L^WT^ (**Figure 6I**).

Addressing the fundamental question of MYT1L’s functional role, our MPRA results are consistent with the predominant MYT1L function of transcriptional repression at direct targets. While MYT1L retains context-dependent dual functionality as both an activator and a repressor, these roles operate at distinct parts of our MYT1L concentration gradient. Repressed target promoters exhibit heightened sensitivity to MYT1L, achieving saturation at significantly lower protein concentrations. Conversely, activated targets require substantially higher protein levels to reach saturation. In the context of human neurodevelopmental pathology, this kinetic divergence offers a mechanistic explanation for MYT1L haploinsufficiency. Because activated elements saturate at high doses, even a partial loss of MYT1L protein expression in heterozygous LoF conditions may selectively destabilize delicate dose thresholds of activated genes. This provides a molecular framework for how gene dosage deficiencies disrupt typical neurodevelopment.

The pathogenic MYT1L^G527R^ missense mutation profoundly impairs normal MYT1L function, producing a molecular phenotype distinct from the simple dosage loss observed in haploinsufficient models. MYT1L^G527R^ exhibits near-complete saturation of repressed targets at the lowest dose and significantly reduced magnitude in activation response across titrated protein concentrations compared to wild-type MYT1L. For human carriers harboring this missense variant, these findings demonstrate that pathology is not simply driven by partial LoF or dosage reduction. Instead, carriers are likely to experience developmental phenotypes caused by transcriptional dysregulation, wherein a major potential consequence is heightened repression of neural progenitor and non-neuronal targets leading to precocial neuronal differentiation and impaired maturation.

A surprising finding from our systematic motif perturbation is that a substantial portion of MYT1L-mediated transcriptional effects are not driven by the canonical core motif. Fully perturbed elements with all canonical motifs disrupted, many MYT1L-bound loci naturally lacking canonical motifs, and MYT1L-unbound open chromatin loci still displayed significant expression changes in response to MYT1L. Furthermore, response magnitudes were strongly associated with per element sequence context rather than canonical motif copy number alone since we see Unperturbed, Partially Perturbed, and Fully Perturbed elements behave similarly. This implies that MYT1L target recognition and interaction rely heavily on non-canonical binding mechanics such as secondary DNA structural features or protein-protein interactions with co-factors and chromatin complexes. Functionally, these results indicate that MYT1L does not operate exclusively through recognition of the canonical motif, consistent with previous studies^37–39^ investigating mammalian C2H2 zinc finger protein binding modalities. Instead, MYT1L is functionally versatile with a complex set of mechanistic rules.

## Methods

### CUT&RUN motif analysis

#### Peak filtering and background matching

MYT1L CUT&RUN peaks from wild-type adult PFC^23^ (MACS2 narrowPeak, q ≤ 0.05) were intersected across three wild-type replicates to define 29,882 reproducible regions. For each region, the summit was taken from the replicate with the highest fold enrichment, and the peak score was the mean MACS2 fold enrichment at the summit (signalValue) of the overlapping peak in each replicate. Regions sharing a summit were collapsed, keeping the highest score, leaving 28,013 unique summits. Windows of 601 bp (summit ± 300 bp) were extracted from mm10, and windows extending past a chromosome end or containing > 5% N were removed. As an accessibility-matched background, we used a 601 bp window centered on ATAC-seq peaks from age-matched tissue^28^ with no CUT&RUN peak within 1 kb. Each bound and background window were stratified using the following criteria: TSS stratum by proximity (≤ 1 kb, 1-10 kb or > 10 kb from the nearest GENCODE vM25 TSS) and the same GC-content (25 bins) and RepeatMasker soft-mask fraction (5 bins) stratum. Then each bound window was paired with one background window by sampling without replacement from the same stratum. When a stratum was exhausted, the GC and repeat bins were widened (±1 bin each starting with GC-content) within the same TSS stratum only (TSS stratum was not allowed to move). Because the background pool (∼19,100 windows) limits how many bound windows can be matched without GC drift, Figure 1A-C uses 8,000 CUT&RUN summits drawn uniformly at random (NumPy default_rng, seed 0); 7,999 passed sequence filters and all were matched. Canonical MYT1L sites were counted as exact matches of AAGTT or its reverse complement AACTT, allowing overlaps.

#### Statistical methods for motif analysis

Site-count enrichment (Figure 1A) is the number of bound windows divided by the number of background windows carrying exactly *k* sites, with *k* ≥ 5 pooled. For each site count (*n* = 0-6, discrete), P(bound) = bound_n_ / (bound_n_ + background_n_) with a Wald 95% confidence interval (Figure 1B), and the empirical log-odds of binding is ln(bound_n_ / background_n_) (Figure 1C); 601 bp windows binned by motif count with fewer than 30 observations were excluded, and thus, 66 windows with > 6 sites were omitted. The line in Figure 1C is a least-squares fit of the binned log-odds weighted by the number of windows per bin. The per-site odds ratio was confirmed by binomial logistic regression of bound status on site count across the 15,932 individual windows, and linearity was tested by adding a quadratic term. Pearson is computed across the seven bins and measures linearity only. For Figure 1D and Figure 1E, all 28,012 summits were split by whether ≥ 1 canonical site lay within ± 300 bp of the summit, and peak scores were compared with a two-sided Mann–Whitney U test (Figure 1D) and a two-sample Kolmogorov–Smirnov test (Figure 1E).

### Reanalysis of in vitro and in vivo RNA-seq data

#### Data preprocessing and filtering

For the in vitro analyses, MYT1L ChIP-seq peaks and FPKM values were obtained from Mall et al.^1^ Peaks were annotated with HOMER annotatePeaks.pl (mm10) and restricted to promoter-TSS annotations (1,123 peaks), and peak sequences were extracted from mm10 with the getfasta command from bedtools v2.30.0. Overexpression (OE) log_2_FC was log_2_ of FPKM in MEFs 48 h after Myt1l induction over rtTA control MEFs, and knockdown (shRNA) log_2_FC was log_2_ of the mean FPKM of two Myt1l shRNAs over control shRNA in primary hippocampal neurons. Promoters with an undefined ratio (FPKM of zero) were excluded, leaving 1,083. Motif count was the number of exact matches to AAGTT/AACTT in the peak sequence. Promoters were classified as activator targets when OE log_2_FC > 0.1 and shRNA log_2_FC < −0.1, and as repressor targets when OE log_2_FC < −0.1 and shRNA log_2_FC > 0.1. For the in vivo analyses, differential expression results from bulk RNA-seq from E14 mouse brain (Het/Hom KO and WT *Myt1l*) were joined to promoter-TSS regions from MYT1L HOMER-annotated CUT&RUN peaks^23^, resulting in 231 bound promoters with differential expression data. Genes were classified as activator targets when logFC < −0.1 in both Het and Hom, and as repressor targets when logFC > 0.1 in both.

#### Statistical methods for reanalysis of expression data

Agreement between *in vitro* assays and between genotypes (*in vivo*) was measured by Pearson correlation. *In vitro* promoters with 0–4 motifs (*n* = 1,070) were analyzed by a ordinary least squares linear model using the following formula: log_2_FC ∼ motif_count. |OE log_2_FC| was compared across motif-count bins by one-way ANOVA, separately for activator and repressor targets, with a Kruskal-Wallis test as a rank-based check. Differentially expressed genes from *in vivo* RNA-seq with genotype FDR < 0.2 were used to compare |logFC| between Het and Hom, which was then compared within genes using a two-sided paired Wilcoxon signed-rank test. Activated and repressed targets were compared within each genotype by a two-sided Mann–Whitney U test; error bars are 95% bootstrap confidence intervals (1,000 resamples). Analyses were run in Python 3.9 with NumPy 2.0, SciPy 1.13, statsmodels 0.14, pandas 2.3, Biopython, matplotlib 3.9 and seaborn 0.13.

#### Inducible MYT1L expression vector cloning

Lentiviral plasmids containing rTetR (plasmid #20342) and mouse MYT1L (plasmid #27152) were obtained from Addgene. Using InFusion cloning, a puromycin resistance cassette followed by an in-frame T2A sequence were cloned upstream of the rTetR CDS. The human MYT1L^WT^ and MYT1L^G527R^ MYT1L CDS were synthesized by GenScript and were used to replace the mouse MYT1L CDS in Addgene plasmid #27152. An EGFP-T2A cassette was cloned upstream of the human MYT1L CDS. InFusion cloning products were transformed into NEB Stable Competent *E. coli*, plated on carbenicillin containing agar plates, and incubated at 30°C overnight. After overnight growth, single colonies were picked and grown in a 5mL liquid culture containing carbenicillin overnight. Plasmid DNA from 80% of each liquid culture was purified using a ZymoPURE Plasmid Miniprep Kit, and the remaining culture was stored at −80°C in 20% glycerol. Purified plasmids were submitted to Plasmidsaurus for sequence confirmation. Upon receipt of sequence confirmation, glycerol stocks were thawed and grown in 100mL cultures and purified using a ZymoPURE II Plasmid Maxi Prep Kit.

#### Cell culture and cell line generation

Lenti-X 293T cells were obtained from Takara Bio, plated in T75 flasks, and maintained in DMEM supplemented with 10% FBS and 1% pen-step. After reaching 80% confluency, cells were dissociated using 0.25% trypsin (Gibco), and 3.5×10^6^ cells were transfected (Lipofectamine 3000) with 2^nd^ generation lentiviral packaging plasmids, psPAX6 and pMD2.G, along with either rTetR or MYT1L transfer plasmids at a X:Y:Z molar ratio, respectively and incubated in serum and antibiotic free DMEM for 24 hours. Every 24 hours for 2 intervals post-transfection, fresh media was added to the cultures. After a 72-hour incubation period, lentiviral supernatant was collected and concentrated using Lenti-X Concentrator (Takara Bio).

HEK293 cells obtained from ATCC were maintained in EMEM (Fisher Scientific), 10% FBS (Gibco), and 1% pen-step (Gibco). HEK293 cells were transduced with a serial dilution of rTetR lentivirus and incubated for 72 hours with a media change 24 hours after transduction. 72 hours after transduction, cultures were treated with 2ug/mL of puromycin for 7 days with media and antibiotic replacement every 2 days. Cultures were then stained with crystal violet and a colony count was performed to determine a functional titer. Transduction was performed with the MYT1L viral vector as described above, and cultures were treated with 0.5µg/mL of doxycycline for 24 hours and processed using FACS to determine a functional titer. After generating functional titers, a fresh vial of HEK293 cells was thawed and cultured for 48 hours. Cells were dissociated and 3×10^5^ cells were transduced with the rTetR vector (MOI = 5). Allowing 72 hours post-transduction for viral integration, cells were selected 7 days with 2ug/mL of puromycin. Upon obtaining a pure population of rTetR integrands, cells were transduced with the Tet-O-MYT1L vector (MOI = 20). After 72 hours, cells were treated with 0.5µg/mL of doxycycline for 24 hours and single-cell sorted gated on GFP+ into a 96-well plate. Clonal populations were expanded, and the 6 most robust cultures were selected for validation.

### MPRA library design

#### Selection and Centering of Genomic Loci

In vivo MYT1L CUT&RUN^23^ peak regions derived from embryonic day 14 (E14) brain and adult prefrontal cortex (PFC) tissues were filtered for occurrences of the core MYT1L binding motif 5’ AASTT 3’ where S = G or C. To maintain compatibility with high-throughput synthesis limits, loci with distance between motifs exceeding 594 bp were excluded. Loci were selected across promoters with 1, 2, 3, or 4 core motifs and prioritized using RNA-seq expression parameters (|logFC| ≥ 0.35) to retain sequence diversity and account for the relatively small effect sizes observed in bulk RNA-seq due to indirect target effects. Genomic coordinates were re-centered to standardize all library elements to a uniform length of 594 bp. For loci containing a single core motif, window boundaries were centered on the motif position. For loci containing multiple motifs, boundaries were placed to equalize the flanking genomic sequence length upstream of the first motif and downstream of the final motif.

To evaluate single-site necessity and multi-site synergy, systematic motif perturbations were generated for each genomic sequence. Using the selected MYT1L-bound, motif-containing loci, motifs were perturbed to destroy binding while preserving surrounding flanking context: 5’ AAGTT 3’ was scrambled to 5’ GTATT 3’ and 5’ AACTT 3’ was scrambled to 5’ AATAC 3’. For every target locus, all possible mathematical combinations (1 to *N* motifs) of intact and scrambled motif states were designed alongside the wild-type sequence.

In addition to MYT1L-bound, motif-containing peaks, three additional element types were included in the design: 1) MYT1L-bound, without an instance of the canonical core motif from CUT&RUN peaks (centered on peak midpoint), 2) open chromatin loci from age and tissue match ATAC-seq peaks (centered on peak midpoint), and 3) full-length single nucleotide scrambled sequences of the three genomically derived sequence categories described above. Lastly, promoter regions from four benchmarked MYT1L target genes were included as well (*Rarb*^14^, *Cfh*^13^, *Lrig3*^13^, and *Pou1f1*^14^).

#### Combinatorial Motif Perturbation and Control Architecture

To evaluate single-site necessity and multi-site synergy, systematic motif perturbations were generated for each genomic sequence. Motifs were altered by single-nucleotide scrambling to destroy binding while preserving surrounding flanking context: 5’ AAGTT 3’ was scrambled to 5’ GTATT 3’ and 5’ AACTT 3’ was scrambled to 5’ AATAC 3’. For every target locus, all possible mathematical combinations (1 to *N* motifs) of intact and scrambled motif states were designed alongside the wild-type sequence.

#### Fragment Splitting, Subpooling Tags, and Oligo Assembly

To synthesize 594 bp sequences within long-oligo synthesis length limits, each sequence was split into two fragments of lengths 311 bp and 313 bp sharing a 30 bp internal overlap region (Fragment A: nt 1–311; Fragment B: nt 281–594).

Each 311 bp fragment was flanked with the following: Internal adapter sequences and restriction-site padding (AscI), subpool-specific primer binding sites containing deoxyuridine (dU; **Supplemental Table 2**) modifications to facilitate selective PCR amplification of distinct library subpools and Hierarchical Multiplexed Pairwise Assembly^30^ of oligo pairs (**Figure S1**), universal Twist primer pairs (5’-AGTCGCCAGAAGACGTGTTC-3’ and 5’-AGGTGGTAGTTACGGTCGGA-3’). The final synthesized oligonucleotide construct length was standardized to 399 nt across all subpools and synthesized *en masse* using Twist Bioscience’s Multiplexed Gene Fragment synthesis platform.

#### Hierarchical multiplexed pairwise assembly

The Multiplexed Gene Fragment pool from Twist was delivered as dsDNA and resuspended in IDTE pH 8.0 at final concentration of 10 ng/µL. Subpools of the library were amplified across 5 technical replicates in 100 µL split into 20 µL reactions with the following reaction mixture per 20 µL reaction (reduced sampling error from low volume pipetting of dsDNA fragment pool): 10 µL of 2x KAPA HiFi HotStart Uracil+ ReadyMix, 1 µL each of 1 µM dU primers, 0.5 µL dsDNA fragment pool, and 7.5 µL of Molecular Biology Grade H_2_O. The following thermal cycler conditions were used: 1) 98°C for 2 minutes, 2) 98°C for 20 seconds, 3) 65°C for 15 seconds, 4) 72°C for 20 seconds, and 5) 72°C for 1 minute where steps 2-4 were repeated 11 times for a total of 12 cycles. Technical replicate reactions were pooled, purified with a one-sided magnetic bead purification (Mag-Bind TotalPure NGS) using a 1.2x bead to sample ratio, and eluted in 20 µL of H_2_O following the manufacturer protocol. After an initial QC of the purified amplicons using a D1000 TapeScreen (Agilent), 5 µL of each purified PCR was used to generate Illumina sequencing libraries. Primers with complementarity to the dU oligo priming sequence with partial Illumina adapter overhangs were used to amplify each subpool using the thermal cycling conditions listed above, brought up to 100 µL, purified with one-sided magnetic bead purification using a 1.2x bead ratio, and eluted in 10 µL of H_2_O. Next, we performed an index PCR using a universal I5 primer and unique I7 primers with complementarity to the primer overhangs in the previous step to allow demultiplexing of individual samples. Index PCR reaction mixtures were as follows: 10 µL of 2x NEBNext Ultra II Q5 Master Mix, 1 µL each of 1 µM index primers, 10 µL purified amplicons from previous step. Index PCR cycling conditions were as follows: 1) 98°C for 2 minutes, 2) 98°C for 20 seconds, 3) 69°C for 15 seconds, 4) 72°C for 20 seconds, and 5) 72°C for 1 minute where steps 2-4 were repeated 8 times for a total of 9 cycles. Index PCRs were brought up to 100 µL with H_2_O, purified using a 1.2x bead to sample ratio, and eluted in 20 µL of H_2_O. Purified index PCRs were quantified using a dsDNA BR Assay Kit on a Qubit 3 Fluorometer (Invitrogen) to calculate volumes for equimolar pooling. Pooled index PCRs were submitted to the DNA Sequencing Innovation Lab at WashU Medicine and sequenced on an Illumina MiSeq with 500 cycles. Upon confirmation of synthetic DNA representation, we followed a simplified version of Hierarchical Multiplexed Pairwise Assembly^30^ (HMPA) of library inserts (**Figure S1**). Using 10 µL of the purified PCR product from initial subpool amplification, we performed Uracil-Specific Excision Reagent (USER, NEB) reactions in 20 µL with the following mixture: 1 µL USER enzyme, 2 µL rCutSmart, 10 µL purified PCR, 7 µL H_2_O. USER reactions were incubated at 37°C for 1 hour and followed by a one-side magnetic bead purification with a 20 µL elution in H_2_O. To remove residual primer binding overhangs and expose the complementary regions of designed sequence pairs, we generated blunt ends using the NEBNext End Repair Module in 50 µL reactions with the following mixture: 2.5 µL End Repair Enzyme Mix, 5 µL of 10x End Repair Reaction buffer, 20 µL of purified USER reaction, and 22.5 µL of H_2_O. End Repair reactions were incubated for 30 minutes at 20°C and then 15 minutes at room temperature followed by a 1x magnetic bead purification. Purified End Repair product was quantified using a dsDNA BR Assay Kit on a Qubit 3 Fluorometer, and 1.5 ng/µL dilutions of each sample were made. Paired subpools containing fragments with complementary ends were used as template for a stitching PCR for 10 cycles followed by 10 more PCR cycles with addition of flanking primer for amplification of stitched product. Stitching PCRs were set up in 18 µL reactions with the following mixture: 10 µL 2x NEBNext Ultra II Q5 Master Mix, 3 ng (2 µL) of each subpool pair, and 4 µL of H_2_O. Cycling conditions were as follows: 1) 98°C for 2 minutes, 2) 98°C for 20 seconds, 3) 60°C for 15 seconds, 4) 72°C for 20 seconds where steps 2-4 were repeated 9 times for a total of 10 cycles followed by a hold at 50°C. Upon reaching the 50°C hold, 1 µL of each 10 µM flanking primer was added to the reactions. The 50°C hold was then skipped for continued cycling as follows: 1) 98°C for 20 seconds, 2) 65°C for 15 seconds, 3) 72°C for 30 seconds, 4) 72°C for 2 minutes where steps 1-3 were repeated 9 times for a total of 10 cycles. Stitched PCRs were purified using a one-sided magnetic bead ratio of 0.7x and eluted in 20 µL of H_2_O. Purified stitched products were run on a D1000 TapeScreen for QC.

### HMPA fragment cloning

#### Vector cloning

We modified pLKO.3G to use as the MPRA library vector. First, we first swapped the EGFP coding sequence with the mCherry2 coding sequence split by a canonically spliced intron^40^ with an hCL1 and hPEST signal at the 3’ end of the reporter to reduce cytotoxicity of excess protein. This was achieved by digesting pLKO.3G with BamHI and EcoRV to remove EGFP, and the mCherry2-hCL1-hPEST sequence was amplified from an in-house plasmid (p833) with flanking primers that contained In-Fusion (Takara) compatible overhangs as well as NheI and KpnI restriction sites in the reverse primer needed our Illumina sequencing library preparation protocol. Linearized pLKO.3G and insert PCR product was cloned at a 3:1 (insert:vector; 200 ng total DNA) ratio following the manufacturer protocol. We used 5 µL of unpurified In-Fusion reaction products to transform 45 µL of NEB Stable Competent *E. coli*. Transformations were performed following standard chemically competent transformation protocols and plated on agar plates containing 100 µg/mL of carbenicillin and incubated overnight at 30°C. The following day, single colonies were picked and grown as 2 mL liquid cultures at 30°C overnight. 500 µL of culture was preserved as a glycerol stock (20% glycerol final) and stored at −80 °C. The remainder of each culture was miniprepped and sequenced by Plasmidsaurus. A single sequence-confirmed plasmid was then digested BamHI and PacI to remove the hPGK promoter. We opted for a truncated CMV (tCMV) enhancer-promoter sequence that produces mid-range basal expression in HEK293 cells^41^, giving us the ability to detect both activated and repressed MPRA elements. A fragment containing the cPPT/CTS element (removed with BamHI/PacI digest) and truncated CMV were In-Fusion cloned into the pLKO.3G-mCherry2 plasmid as described above. The insertion of the KpnI site from the mCherry2 reverse In-Fusion primer resulted in KpnI sites that flanked the WPRE cassette. Therefore, we took a sequence-confirmed pLKO.3G-tCMV-mCherry2 plasmid, digested with KpnI, generated blunt ends with the NEBNext End Repair Module (necessary for removing the 3’ KpnI site), and reintroduced the WPRE cassette with on the 5’ KpnI site via In-Fusion cloning. The resulting plasmid constituted our MPRA expression vector.

#### MPRA library and barcode cloning

We obtained an ssODN (IDT) flanked by NheI (5’) and KpnI plus extra vector complimentarity (3’) restriction sites that contained an empirically null 3’UTR fragment^42^ from the human CNTF gene with a variable 15 nt barcode sequence at the 3’ end. dsDNA was generated from the barcode ssODN with the following reaction mix: 100 µL of 2x NEBNext Ultra II Q5 Master Mix, 1 µM (final) of reverse primer, 1 µM (final) of ssODN, and up to 200 µL with Molecular Biology Grade H_2_O. This reaction mix was split into 10 x 20 µL reactions and incubated with a single cycle as follows: 98°C for 2 minutes, 65°C for 30 seconds, 72°C for 2 minutes. Following incubation, each 20 µL reaction was pooled and purified using a 1.8x magnetic bead ratio and eluted in 44 µL of H_2_O. Purfied barcode dsDNA was digested with NheI in a 50 µL reaction, purified with a 1.8x magnetic bead purification, and eluted in 50 µL of H_2_O. The pLKO.3G-tCMV-mCherry2 plasmid was digested with AscI and KpnI, and both linearized vector backbone and the tCMV-mCherry2 fragments were gel purified. The tCMV-mCherry2 fragment was further digested with NheI and dephosphorylated with rSAP (NEB). Digested dsDNA barcode and tCMV-mCherry2 fragments were ligated at a 1:1 molar ratio using T4 DNA ligase (Qiagen). HMPA generated MPRA library elements contained 5’ and 3’ complementarity to AscI cut end of the pLKO.3G vector and 5’ end of the tCMV-mCherry2-3’UTR-BC fragment, respectively. Finally, the MPRA elements, tCMV-mCherry2-3’UTR-BC fragment, and pLKO.3G vector were cloned using Gibson Assembly (NEB) at a 2:2:1 molar ratio for each HMPA stitched library subpool (8 total). Each Gibson Assembly reaction was purified using magnetic beads at a 2x ratio and eluted in 10 µL of H_2_O. Half of each purified Gibson assembly was used to electroporate 45 µL of electrocompetent *E. coli* (generated in-house from NEB Stable Competent Cells) in duplicate using a 2 mm cuvette in a MicroPulser Electroporator (BioRad) with a 2.5 kV pulse. Duplicate electroporations were pooled and plated individually at a 1:100 dilution on agar plates containing carbenicillin to assess competency. The remaining volume of all subpools was pooled together to grow overnight in a 400 mL liquid culture at 30°C. The next day, liquid cultures were maxiprepped, and purified plasmid was quantified using a NanoDrop spectrophotometer (ThermoFisher).

#### PacBio long-read sequencing

8 µg of purified MPRA plasmid was used to generate Kinnex (PacBio) compatible fragments with the following reaction mix: 800 µL of 2x NEBNext Ultra II Q5 Master Mix, 80 µL each of 10 µM primers flanking the 5’ end of HMPA inserts and 3’ of the barcode with Kinnex compatible overhangs, 8 µg pDNA, and up to 1.6mL with Molecular Biology Grade H_2_O. The total PCR reaction mix was split into 16 x 50 µL reactions with the following cycle conditions: 1) 98°C for 2 minutes, 2) 98°C for 20 seconds, 3) 65°C for 15 seconds, 4) 72°C for 3 minutes, and 5) 72°C for 5 minutes where steps 2-4 were repeated 4 times for a total of 5 cycles. All completed PCRs were pooled into a single volume and then distributed equally into 4 x 1.5 mL microcentrifuge tubes to perform a 0.4x magnetic bead purification. All Kinnex ready PCR purification were pooled and submitted to GTAC@MGI for Kinnex library preparation and sequencing on a PacBio Revio SMRT cell. Read Segmentation was performed by GTAC@MGI, and element-barcode identification was performed by aligning reads to a custom MPRA library design reference using the aligner function in Dorado v0.7.2+9ac85c6. Alignments were filtered using Samtools v1.13, and barcodes were extracted using a custom Python script.

#### MPRA library transfections and sorting

MYT1L-inducible HEK293 cells were reverse transfected at a density of 5×10^6^ with 10 ug of MPRA library pDNA using Lipofectamine 3000 and cultured in 15 mL of EMEM supplemented with 10% Tet System-Approved FBS (Gibco) with no antibiotic for 24 hours at 37°C in T150 culture flasks. After 24 hours of incubation with transfection reagents, cells were visually inspected to confirm successful library transfection via mCherry expression. Upon confirmation, cells were dissociated using 0.25% trypsin, centrifuged at 100 × *g* for 5 minutes and replated in 20 mL of EMEM supplemented with 10% Tet System-Approved FBS and 250 ng/mL of doxycycline (Sigma) in T150 culture flasks. Allowing 24 hours for stable transgene expression, cells were visually inspected to confirm GFP expression as our proxy for MYT1L expression. After transgene expression confirmation, cells were dissociated using 0.25% trypsin, centrifuged at 100 × *g* for 5 minutes, and passed through a 35 µm mesh into a 5 mL FACS tube containing 4 mL of EMEM supplemented with 10% Tet System-Approved FBS. Cell suspensions were sorted using a Beckman Cytoflex SRT. Forward and side scatter were used to identify single cells and applied a loose Y610 positive gate (mCherry positive) to select MRPA library expressing cells. With a collection chamber capacity of 4 collection tubes, we first obtained mCherry positive, GFP negative (no MYT1L, baseline condition) and 2 populations that coexpressed mCherry and GFP split on approximately half of the number of mCherry/GFP positive cells in each population. These 3 populations, were centrifuged at 100 × *g* for 5 minutes, resuspended in 400 uL of media and resorted as follows: mCherry positive, GFP negative cells were resorted on those same gates to ensure that the baseline condition was processed identically to the MYT1L positive populations. The 2 mCherry/GFP double-positive populations were each sorted into 3 sub-bins based on increasing GFP fluorescent intensity while keeping the number of cells collected in each bin approximately equal so that MPRA library representation would be equivalent across sorted bins. Cells collected from sorting were centrifuged at 100 × *g* for 5 minutes, and 500 uL of TRIzol Reagent (Invitrogen) was used to lyse cells for each sample. TRIzol lysates were stored at −80°C until processing.

#### Protein purification and quantification

Independent biological replicates were transfected, dox-induced, and sorted as described above. After sorted cells were pelleted, they were resuspended and washed in 500 uL of 1x PBS and centrifuged at 100 × *g* for 5 minutes. These independent replicates were lysed in 20 uL of 1x RIPA buffer (Cell Signaling) plus 1x protease inhibitor (Roche) by fully resuspending cell pellets by pipetting and incubating on ice for 15 minutes. After incubation, lysates were centrifuged at 14,000 × *g* for 10 minutes, and supernatant was transferred to a new tube to remove cellular debris. Protein supernatant was quantified in duplicate using a Pierce BCA Protein Assay Kit (ThermoFisher) following the manufacturer protocol and 562 nm absorbance was measured on an Agilent BioTek Cytation 5 Cell Imaging Multimode Reader. Quantified protein was run on a capillary Western blot system (Jess Automated Western System, R&D Systems by Biotechne) following the manufacturer protocol for multiplexing chemiluminescent Anti-Mouse and Anti-Rabbit Detection Module. Primary antibodies and final concentrations: MYT1L (Proteintech, 25234-1-AP, 1:10,000), beta Actin (Invitrogen, MA5-15739, 1:100), and GFP (Cell Signaling, #2555S, 1:100).

However, we observed a wide variation in relative levels of intensity across the three antibodies across individual Jess runs, precluding comparisons of ratios across runs. Therefore, protein lysates from both MYT1L^WT^ and MYT1L^G527R^ lines were loaded together on a single plate to reduce run-to-run variation, which allows us to have better relative protein quantification between cell lines for downstream analyses that require MYT1L dosage (**Figure S4**).

#### RNA purification

Once ready to process, lysates were allowed to thaw at room temperature for 5 minutes, and once thawed, 0.2 mL of chloroform per 1mL of TRIzol (100 µL) was added to each sample and mixed thoroughly by shaking for 30 seconds. Following a 3-minute incubation, the TRIzol-chloroform mixtures were phase-separated by centrifugation at 12,000 × *g* for 15 minutes. The aqueous phase from each sample was transferred to a new 1.5 mL centrifuge tube for RNA precipitation. RNA was precipitated from the aqueous phase with addition of 0.5 mL of isopropanol per 1 mL of TRIzol Reagent (250 µL) followed by inverting each tube 10 times to mix. After a 5 minutes incubation at room temperature, precipitated RNA was centrifuged at 20,000 × *g* for 20 minutes. The supernatant was removed from precipitated RNA pellets and washed with 1mL of 75% ethanol. Ethanol washed RNA pellets were then centrifuged at 20,000 × *g* for 15 minutes. After centrifugation, ethanol supernatant was aspirated and RNA pellets were allowed to air dry at room temperature for 5 minutes, and any sample that was not completely dry after this was carefully vacuum dried to reduce inhibition of downstream applications. Dried RNA pellets were DNase treated (TURBO DNA-free Kit, Invitrogen) in a volume of 25 µL containing 2 Units (1 µL) of DNase enzyme with incubation at 37°C for 30 minutes. After incubation, 2 µL of DNase Inactivation Reagent was mixed with each DNase treated RNA with incubation at room temperature for 5 minutes. Inactivated DNase treated RNA was centrifuged at 10,000 × *g* for 1.5 minutes to pellet the DNase Inactivation Reagent. Purified RNA was removed from the DNase Inactivation Reagent pellet and transferred to a new 1.5 mL microcentrifuge tube for downstream applications.

### Illumina sequencing library preparation

#### Reverse transcription

Purified RNA was first reverse transcribed using the SuperScript IV First-Strand Synthesis System (Invitrogen) with the following 30 µL reaction mixture as follows: 17 µL of each RNA was mixed with 1.5 µL of 10 mM dNTPs and 1.5 µL of a 10 µM MPRA library-specific reverse primer (**Supplemental Table 2**) and incubated at 65°C for 5 minutes and then placed on ice for at least 1 minute; a reaction master mix consisting of 6 µL of 5x SSIV Buffer, 1.5 µL of 100 mM DTT, 1 µL of RNasin (Promega), and 1.5 µL of SuperScript IV Reverse Transcriptase per reaction was added to sample after the denature and primer annealing steps and incubated at 55°C for 30 minutes and then 85°C for 10 minutes. After the RT reaction, 1 µL of RNase H (NEB) was added to each sample, mixed with gentle pipetting, and incubated at 37°C for 30 minutes.

#### cDNA amplification and Illumina adapter incorporation

RNase H treated cDNA was amplified using NEBNext Ultra II Q5 Master Mix as follows: 30 µL of cDNA was added to a 70 µL master mix (50 µL of 2x NEBNext Ultra II Q5 Master Mix, 5 µL each of 10 µM MPRA library forward and reverse primers (**Supplemental Table 2**), and 10 µL of Molecular Biology Grade H_2_O). Reactions were thoroughly mixed by pipetting and split into 2x50 µL reactions. A Biorad T100 Thermal Cycler was used with the following thermal cycling conditions: 1) 98°C for 2 minutes, 2) 98°C for 20 seconds, 3) 65°C for 15 seconds, 4) 72°C for 20 seconds, and 5) 72°C for 1 minute where steps 2-4 were repeated 21 times for a total of 22 cycles. Raw PCR products were combined for each replicate for a total of 100 µL and purified with a one-sided magnetic bead purification with a 0.5x bead to sample ratio following the manufacturers protocol. Purified amplicons were eluted in 10 µL of molecular biology grade H_2_O, and representative samples were run on a D5000 TapeScreen (Agilent) for QC. After bringing any sample run on the D5000 TapeScreen was brought back up to 10 µL with H_2_O, the total volume of each purified PCR was digested in a 20 µL reaction as follows: 1 µL NheI-HF (NEB), 1 µL KpnI-HF (NEB), 2 µL rCutSmart (NEB), 6 µL Molecular Biology Grade H_2_O, 10 µL PCR product. Digests were incubated at 37°C for 1 hour, brought up to 100 µL with H_2_O, purified using a double-sided magnetic bead purification (0.8x/1.2x), and eluted in 10 µL of H_2_O. Annealed oligos with either NheI or KpnI compatible overhangs, partial Illumina adapters, and complementary sequence to allow index primer annealing were ligated to purified digests and incubated at 16°C for 1 hour using the following 20 µL reaction mixture: 1 µL T4 DNA Ligase (Qiagen), 2 µL of 10x T4 ligase buffer, 1 µL each of 1 µM NheI and KpnI adapters, 5 µL of Molecular Biology Grade H_2_O, and 10 µL of purified digest. Ligation reactions were brought up to 100 µL using H_2_O, purified using a double-sided magnetic bead purification (0.8x/1.2x), and eluted in 10 µL of H_2_O. Using a universal I5 primer and unique I7 primers to allow demultiplexing of individual samples, purified ligations were amplified in a 50 µL reaction as follows: 25 µL 2x NEBNext Ultra II Q5 Master Mix, 2.5 µL each of primer, 10 µL Molecular Biology Grade H_2_O, and 10 µL of ligation purified product. Indexing PCRs were run with the following cycling conditions: 1) 98°C for 2 minutes, 2) 98°C for 20 seconds, 3) 69°C for 15 seconds, 4) 72°C for 20 seconds, and 5) 72°C for 1 minute where steps 2-4 were repeated 8 times for a total of 9 cycles. Index PCRs were brought up to 100 µL with H_2_O, purified using a double-sided magnetic bead purification (0.8x/1.2x), and eluted in 10 µL of H_2_O. Representative samples of purified index PCRs were run on a D1000 TapeScreen to ensure PCR specific and quantified using the dsDNA BR Assay Kit on a Qubit 3 Fluorometer to calculate appropriate volumes for equimolar pooling. Pooled index PCRs were submitted to GTAC@MGI (Washington University in St. Louis) and run on a Nova-SeqX platform using a NovaSeqXPlus flowcell for 300 cycles.

#### Illumina sequencing data processing

Adapter sequences were trimmed from paired, raw reads using Cutadapt (v5.1), and paired, trimmed reads were merged using PANDAseq (v2.11) requiring at least 50 nt of overlap between paired reads. Barcode sequences obtained from PacBio sequencing were counted in the merged reads using a custom Python (v3.13.0) script that looks for exact sequence matches. Preprocessing of barcode count files was performed in Python where raw counts were required to have at least 8 barcodes for a given element represented in the count data, and a given barcode was required to have at least 25 raw counts in any of the input pDNA sequencing libraries. Filtered raw counts were converted to counts per million (CPM), expression was calculated as log_2_(RNA CPM / DNA CPM) per barcode using input pDNA as the normalizer, and element expression was collapsed on the median barcode expression value. All downstream analysis uses collapsed barcode expression values.

#### Lowest dose Step analysis and statistics

For each element, the step was calculated as the mean across biological replicates of the difference in normalized expression between the baseline condition and the first MYT1L positive bin, pairing the two conditions within each replicate. Elements with fewer than three paired replicates were excluded. Unperturbed elements were classified as follows: responsive late (RL) elements had an uncorrected Kruskal-Wallis p < 0.1 across the six MYT1L positive bins. Among the remaining elements, responsive immediate (RI) elements had a Kruskal-Wallis p < 0.1 across all seven conditions, including the baseline condition, and a Dunn’s post hoc p < 0.1 for the baseline condition versus the first MYT1L positive bin. NR elements had p ≥ 0.1 in both Kruskal-Wallis tests and were excluded from downstream analysis. Elements with a seven-condition p < 0.1 but neither a bin-to-bin difference nor a difference at the first MYT1L positive bin were left unclassified and excluded. Each perturbed element was assigned to the class of its parental element.

Perturbed elements derived from the same parental element share most of their sequence and respond similarly to MYT1L, and the response class is assigned to whole families from the Unperturbed parental element’s test. Elements within a family are therefore not independent observations, and treating each element as independent would overstate the evidence. Comparisons between RI and RLS families, of the step and of the proportions of reproducibly repressed and step-dominant elements, were tested with a family-level permutation test. The observed statistic was the difference in means between the two groups. RI and RLS labels were then randomly reassigned among families, and the difference in means was recalculated. This was repeated 10,000 times, and the two-sided p value was the proportion of permuted differences (two-sided permutation test of the difference of means, where p = (number of permutations with |difference| ≥ |observed| + 1) / 10,001).

Comparisons between element types, which vary within a family, used generalized estimating equations (GEE) clustered by family, and basal expression level was used as a covariate. Elements in the same class in both MYT1L^WT^ and MYT1L^G527R^ were compared pairwise with a Wilcoxon signed-rank test on mean differences. MYT1L^WT^ and MYT1L^G527R^ comparisons of library-wide quantities were tested on per-replicate library means (Welch’s t-test).

The relation between the step and other features of each element was summarized by least-squares regression was used to compare the relation between the step and 1) basal expression, 2) the mean expression across the six MYT1L positive bins, 3) the later change in expression (the first MYT1L positive bin minus the mean of MYT1L bins 4–6, or 4) the range of expression across the six MYT1L positive bins (maximum minus minimum of the condition means), separately for RIS and RLS elements and shuffled controls in each experiment.

#### Hill dose-response modeling

For each element, per-replicate expression values (log2 RNA/DNA) from the six MYT1L-positive bins were modeled as a function of MYT1L concentration. The baseline condition was not included in the fits. The MYT1L concentration assigned to each bin was the mean MYT1L/β-actin protein ratio measured for that bin and MYT1L protein, minus that experiment’s RFP-only background (MYT1L^WT^ 0.83, MYT1L^G527R^ 1.25), giving concentrations of 6.5–58.2 for MYT1L^WT^ and 4.7–35.4 for MYT1L^G527R^. Elements from MYT1L-responsive element families [describe responsiveness test and threshold] were fit separately for WT and MYT1L^G527R^ (486 MYT1L^WT^ and 378 MYT1L^G527R^ elements), of which 453 MYT1L^WT^ and 359 MYT1L^G527R^ returned a fit.

Each element was fit with a four-parameter Hill model, E(C) = E_basal_ + (E_max_ − E_basal_)·Cⁿ/(EC_50_ⁿ + Cⁿ), where E is expression, C is MYT1L concentration and n is the Hill coefficient. All replicate observations were fit by bounded nonlinear least squares (SciPy curve_fit, trust-region reflective algorithm, maximum of 7,500 function evaluations). EC_50_ was bounded between the lowest and 1.5× the highest concentration, E_basal_ within the observed expression range, E_max_ within the observed range extended by 0.05 on each side, and n between 0.01 and 150; for elements whose observed expression range was below 0.1, both expression parameters were instead bounded to the mean expression of all conditions ± 0.05. Fits were initialised at EC_50_ = median concentration, E_max_ = maximum and E_basal_ = minimum observed expression, and n = 1. Goodness of fit was R² = 1 − RSS/TSS. Parameter standard errors were estimated from 200 bootstrap resamples of the observations, each refit by Levenberg-Marquardt within the same bounds.

Fits with R² ≥ 0.3 were retained for parameter analyses. MYT1L-Bound, no-motif and Open Chromatin control elements were excluded. Elements were classified as activated (E_max_ > E_basal_) or repressed (E_max_ ≤ E_basal_), and response magnitude was calculated as E_Δ_ = |E_max_ − E_basal_|. Hill coefficients and EC_50_ values were log_10_-transformed for plotting and parametric tests.

Parameter comparisons between motif-binned elements between activated and repressed elements used two-sided Mann-Whitney U tests. Where several comparisons were drawn on the same panels, p-values were Benjamini-Hochberg adjusted across those comparisons. R² distributions were also compared with a two-sample Kolmogorov-Smirnov test, and proportions (fits passing the R² threshold; activated vs. repressed) with Fisher’s exact test. Linear trends with motif count were tested separately for activated and repressed elements by ordinary least-squares regression of the parameter on motif count (F-test). Whether the activated vs. repressed difference in EC_50_ depended on motif count was tested by two-way ANOVA (type II sums of squares) of log_10_ EC_50_ and log_10_ Hill coefficient with direction, motif count (categorical) and their interaction; within each motif-count bin, activated and repressed elements were compared by Mann-Whitney U with Benjamini-Hochberg adjustment across bins, and bins with fewer than three elements in either group were not tested. Analyses used Python 3.9.23 with NumPy 2.0.2, SciPy 1.13.1, pandas 2.3.1, statsmodels 0.14.5, matplotlib 3.9.4 and seaborn 0.13.2.

## Acknowledgments

We would like to thank Sebastian Alves Ferreira Dias and Gittel Levin for technical assistance with experiments. We would also like to thank Barak Cohen and Michael White for discussions about modeling techniques.

## Author Contributions

Conceptualization: CPF, JDD. Methodology: CPF. Software: CPF. Validation: CPF. Formal analysis: CPF. Investigation: CPF. Data Curation: CPF. Writing - Original Draft: CPF, JDD. Writing - Review & Editing: CPF, JDD. Visualization: CPF. Supervision: JDD. Funding acquisition: JDD

---

**Supplemental Figure 1.**
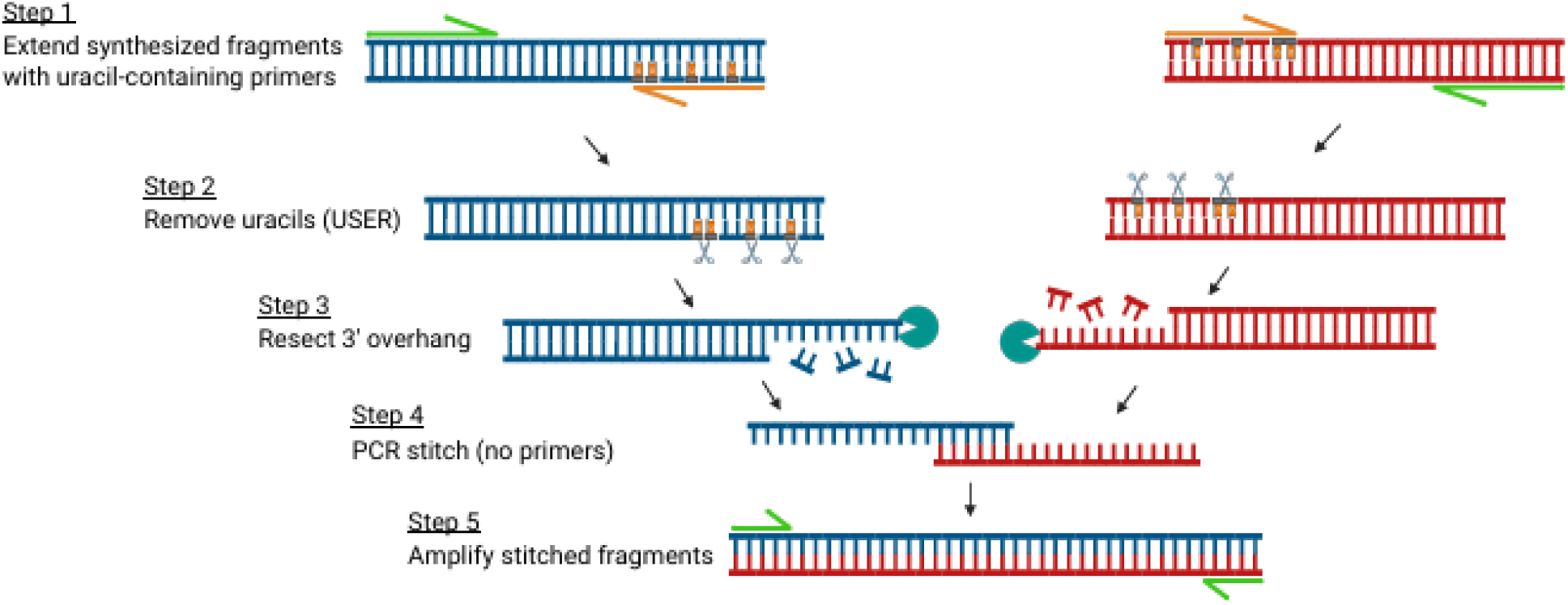
**Cartoon depicting MPRA element stitching by HMPA**

**Supplemental Figure 2.**
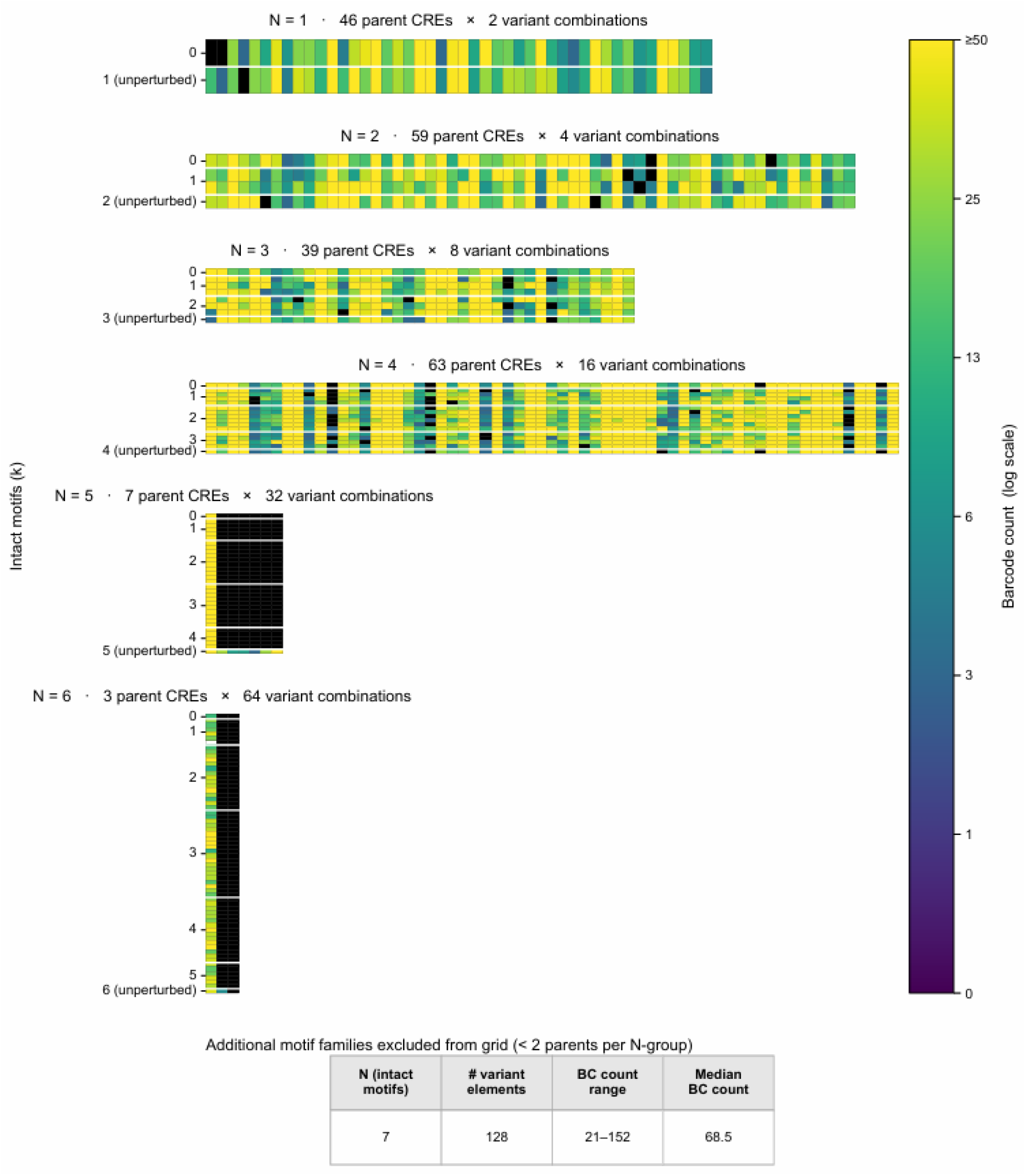
PacBio long-read sequencing. Heatmap barcode identified from PacBio long-read sequencing of the cloned plasmid library; 295,041 unique BCs representing 2276 CREs, mean = 130, median = 42.

**Supplemental Figure 3.**
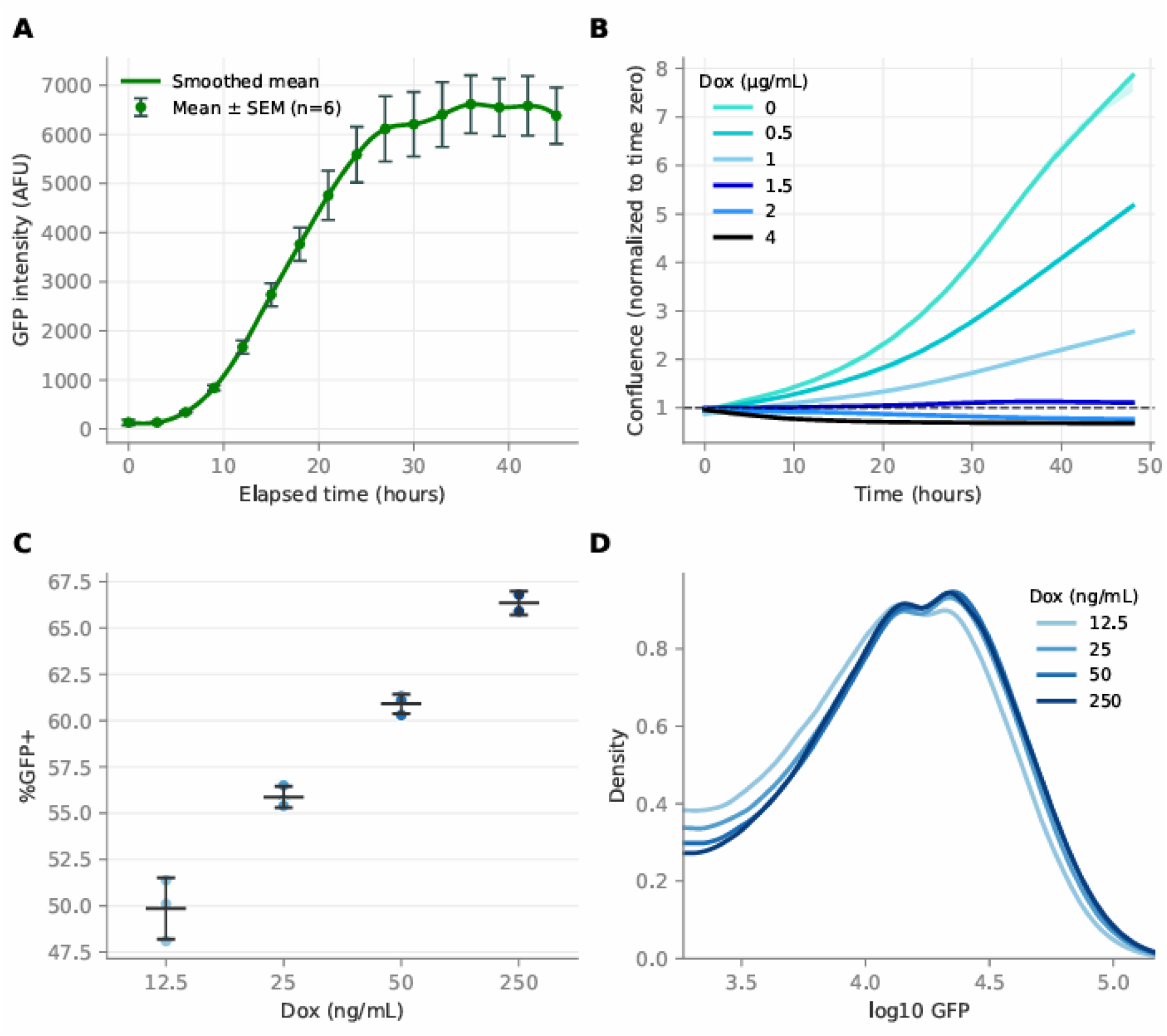
Increasing doxycycline raises the fraction of cells expressing the GFP-MYT1L transgene with little change in the GFP intensity of expressing cells. (**A**) GFP intensity (AFU) was measured every 3 h for 45 h after dox addition using an Incucyte S3. Points, mean ± SEM of n = 6 replicate wells; line, cubic spline through the means. (**B**) Dox kill curve in HEK293 WT cells. Phase-contrast confluence (Incucyte S3) normalized to time zero over 48 h at 6 dox concentrations (n = 2 wells per concentration). Lines, LOWESS fits to all wells; shaded bands, mean ± SEM; dashed line, no change from time zero. (**C**) Percentage of GFP+ cells at each dox dose. Black bars, mean ± SD. Technical sub-samples of a replicate were combined by event weighting (total GFP+ events / total parent events). %GFP+ increased with dose (one-way ANOVA p = 2.0×10^-6^; linear regression on log2 dose R^2^ = 0.92, from 49.9% at 12.5 ng/mL to 66.3% at 250 ng/mL (1.33-fold). (**D**) Distribution of GFP fluorescence (B525-A, log10) among GFP+ events at each dose. Curves are Gaussian kernel density estimates. The median intensity of GFP+ cells changed 1.17-fold between 12.5 and 250 ng/mL, with no further change above 50 ng/mL. Distribution shape was largely preserved across dox dose.

**Supplemental Figure 4.**
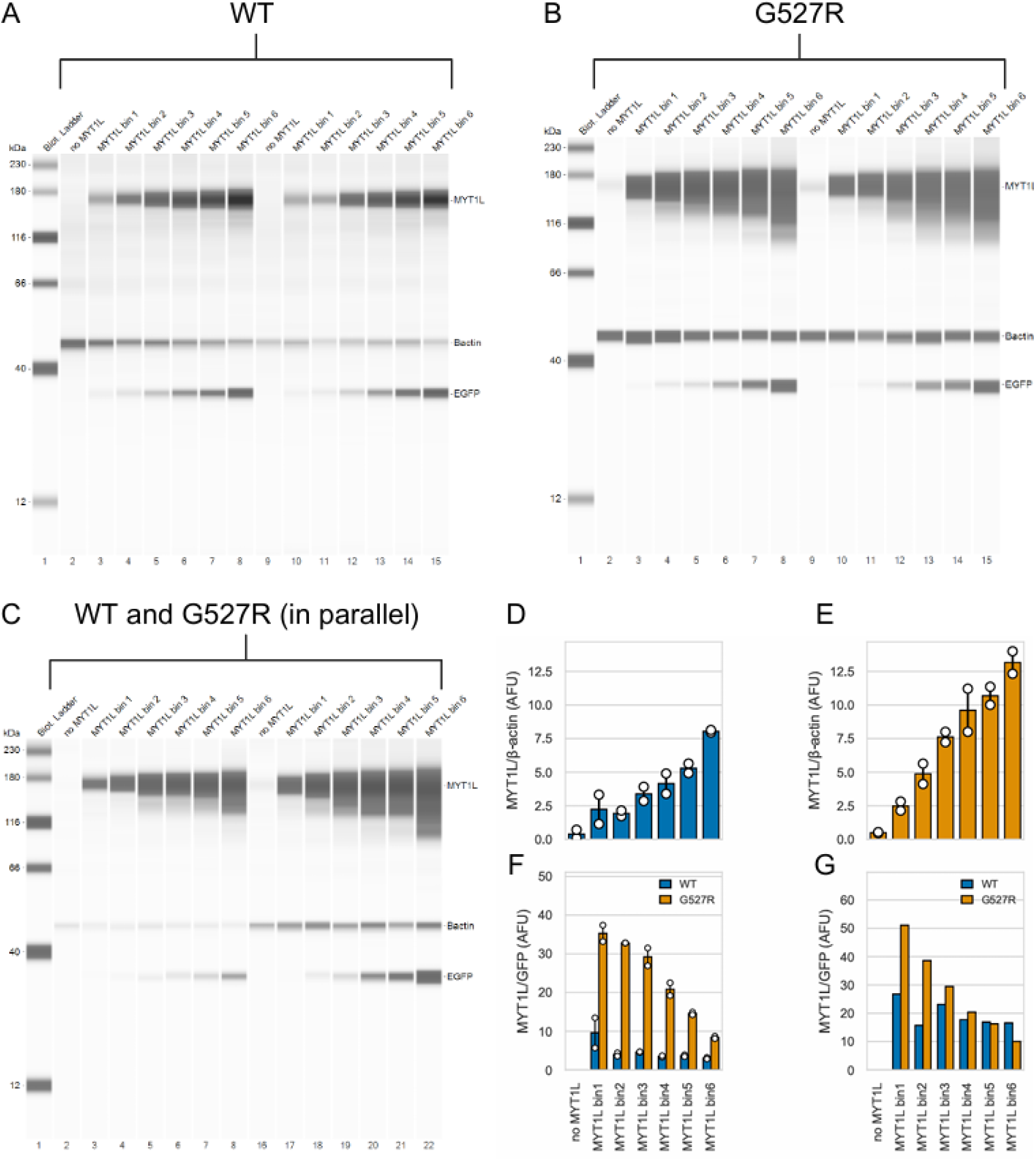
MYT1L^WT^ and MYT1L^G527R^ are detected in sorted cells. MYT1L, GFP, and Bactin proteins were quantified in sorted cells after transgene induction. Uncropped digital blot images for (**A**) MYT1L^WT^; n=2, (**B**) MYT1L^G527R^; n=2, and (**C**) MYT1L^WT^ and MYT1L^G527R^ run in parallel; n = 1. Quantification of MYT1L normalized to β-actin for A and B in (**D)** and (**E**), respectively, and quantification of MYT1L normalized to EGFP from A and B in (**F**) and C in (**G**); bars, mean; point, per-replicate values.

**Supplemental Figure 5.**
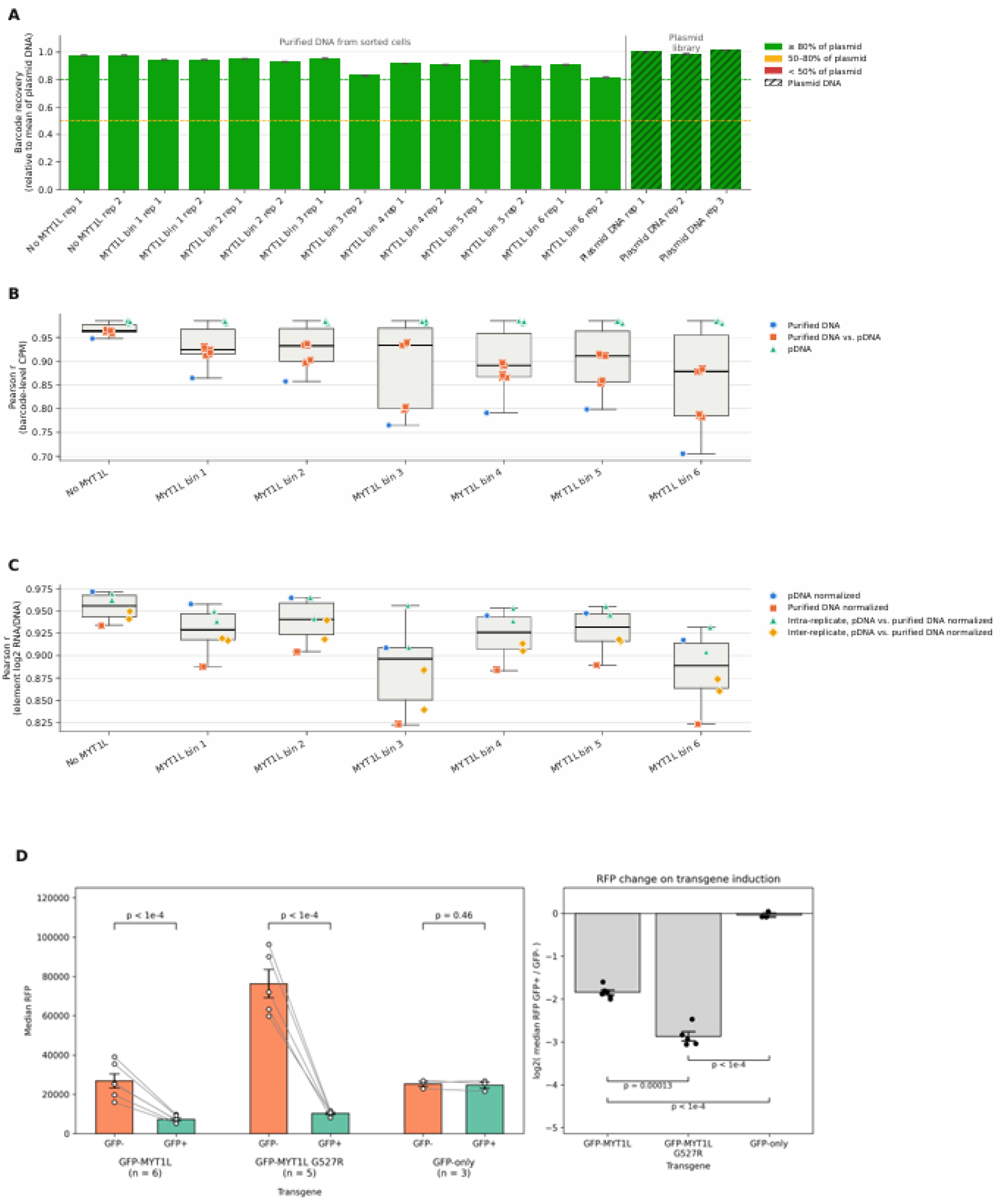
Purified DNA from sorted cells recovers most barcodes and RNA normalization with purified DNA agrees with pDNA normalized values. **(A)** Barcode recovery per sample (≥1 raw read). Bars show the mean across elements ± SE, scaled to the mean recovery of the three pDNA replicates. Bar color marks recovery relative to pDNA with all purified DNA samples recovered ≥ 80% relative to pDNA (range 0.81-0.98). **(B)** Correlation of barcode abundance between purified DNA and pDNA. Pearson r was calculated on barcode-level CPM for every pair. Boxes show the median and interquartile range. **(C)** Expression was calculated from RNA (same lysate as purified DNA) as either log_2_(RNA/pDNA) or log_2_(RNA/purified DNA). RNA Data filtered on > 7 detected barcodes per element and ≥ 25 reads (pDNA normalized) or if their own purified DNA had ≥ 10 reads in that sample (purified DNA normalized). Each point is the Pearson r between two element-level expression sets. Boxes show the median and interquartile range. **(D)** FACS data for reporter RFP expression (Y610-A) in RFP+ cells from three inducible lines: GFP-MYT1L^WT^, GFP-MYT1L^G527R^ and GFP-only. Within each well, RFP+ cells were gated as GFP− (transgene not expressed) or GFP+ (transgene expressed). Left, points show median RFP of each gate per well. Bars show the mean ± SEM across wells, and lines connect the median of each gate of the same sample. Brackets give paired t-tests on log2 per-well medians (GFP-MYT1L p = 5.2 × 10^-7^; GFP-MYT1L G527R p = 1.2 × 10^-5^; GFP-only p = 0.46). Right, per-well log2 ratio of median RFP in GFP+ to GFP− cells. Bars show the mean ± SEM. Brackets give Welch t-tests between lines, uncorrected for multiple comparisons: GFP-MYT1L^WT^ vs GFP-only p = 4.7 × 10^-8^; GFP-MYT1L^G527R^ vs GFP-only p = 1.8 × 10^-8^; GFP-MYT1L^WT^ vs GFP-MYT1L^G527R^ p = 1.3 × 10^-4^. On the plot, p < 1e-4 marks p < 10^-4^.

**Supplemental Figure 6.**
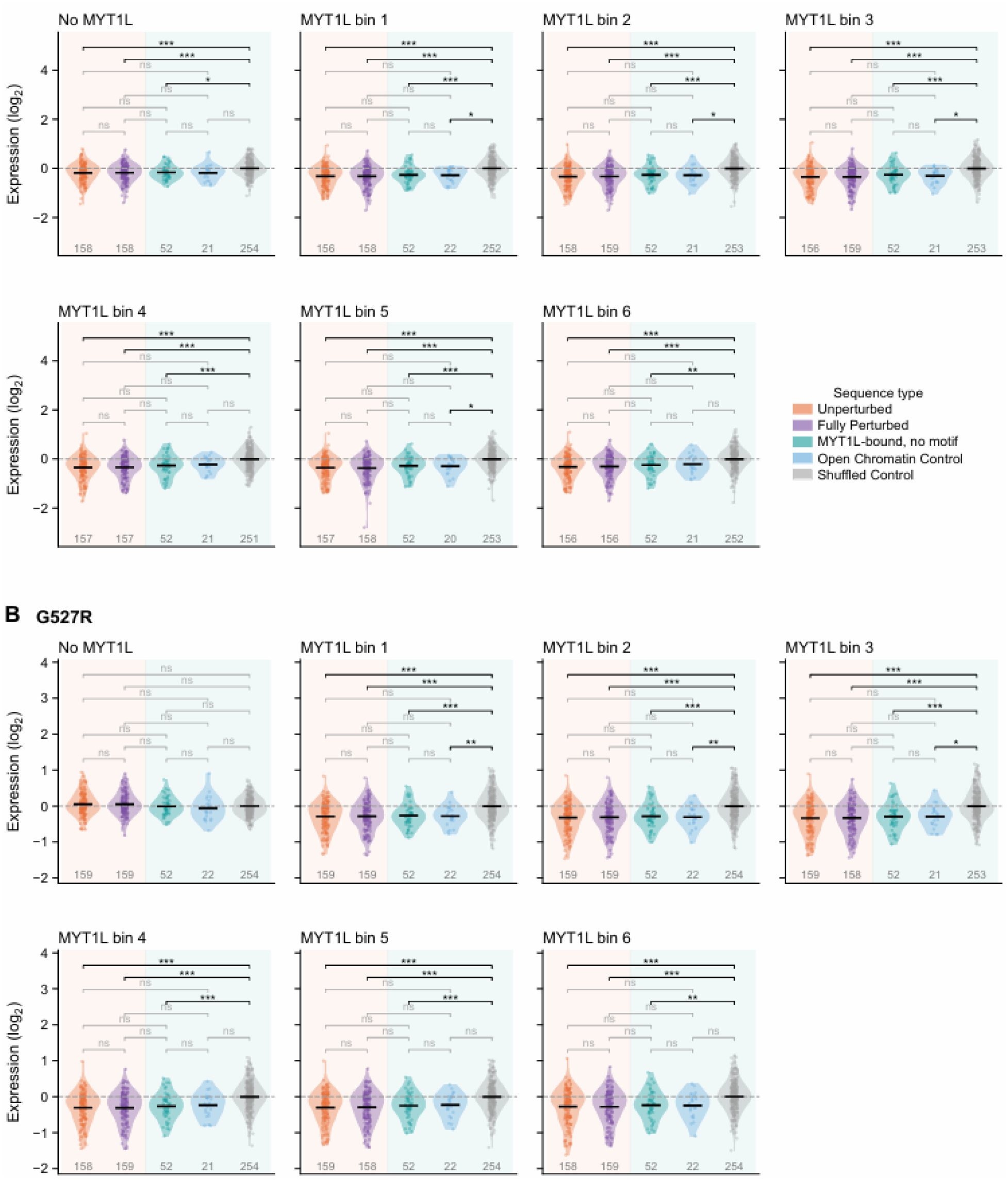
A**l**l **genomic sequence types are expressed below the shuffled controls do not differ from one another in every sorted bin.** (**A**) Each panel is the Step for one condition ordered by increasing MYT1L^WT^. Violins show the distribution across elements, dots are individual elements, and black bars are group means; n per group is printed beneath each violin. Groups were compared by one-way ANOVA (all panels p < 1×10^-8^) followed by Tukey HSD post-hoc tests on all 10 pairs of sequence types. Black brackets: *p < 0.05, **p < 0.01, ***p < 0.001; grey brackets: not significant (ns), with the Tukey-adjusted p-value shown. (**B**) Same as in A, except for MYT1L^G527R^.

**Supplemental Figure 7.**
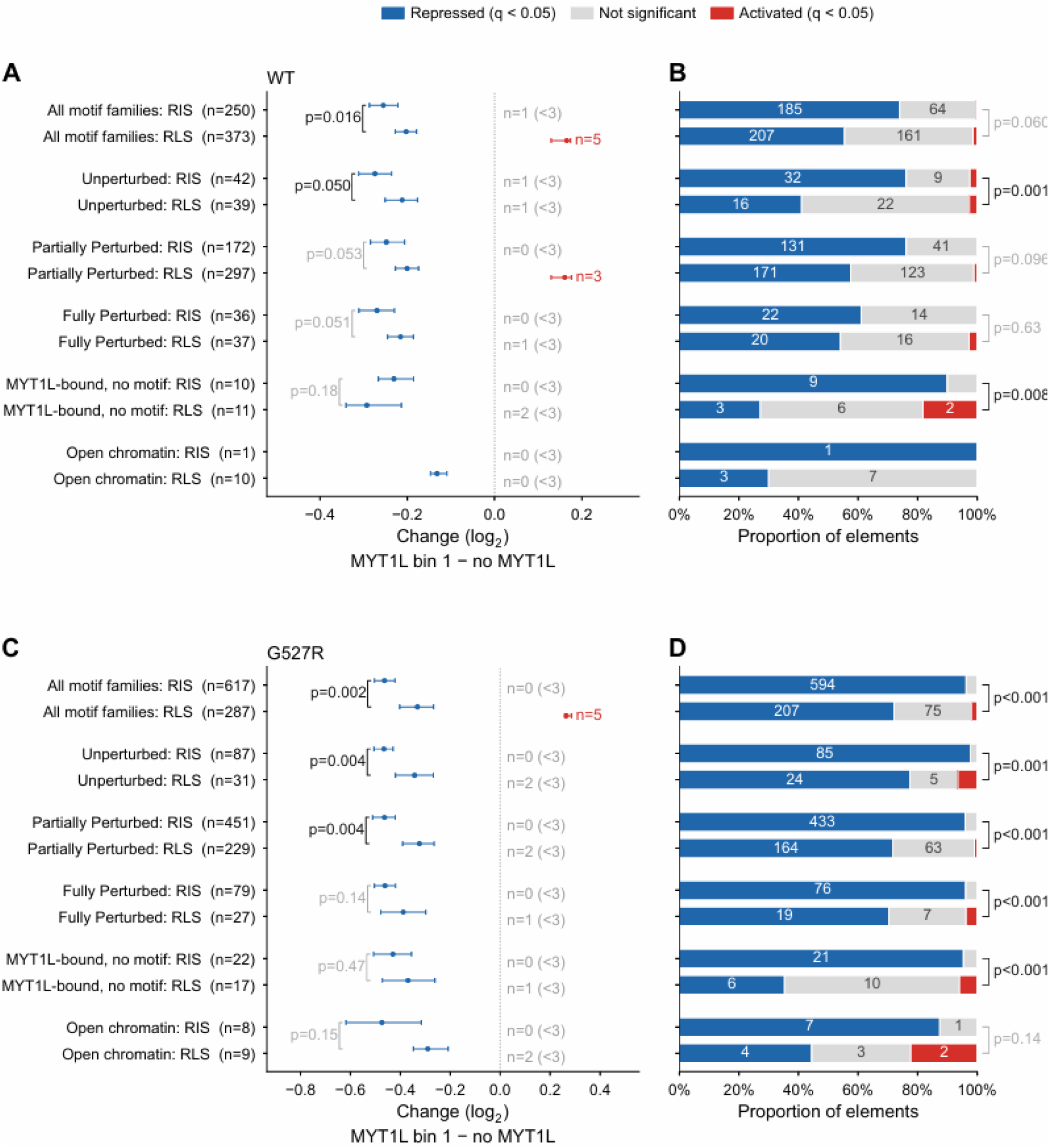
Repression dominates the response at the lowest MYT1L dose. Each element’s per-replicate change was compared with the pooled per-replicate changes of all Shuffled Controls (Welch’s t-test; Benjamini–Hochberg FDR within each genotype), and elements with q < 0.05 were called repressed or activated by the sign of the change. (**A**, **C**) Mean change of repressed and activated elements. Groups with fewer than three elements are not plotted and their count is given instead. Points, means; error bars, 95% confidence intervals from bootstrap resampling of Unperturbed families; dotted line, no change. Brackets compare RI and RL repressed elements, with p from permuting class labels across families; grey brackets, not significant. (**B**, **D**) Proportion of elements called repressed (blue), not significant (grey) or activated (red) among all tested elements. Labels, number of elements. Brackets compare the proportion repressed between RIS and RLS (Unperturbed family permutation, as in A); grey brackets, not significant.

**Supplemental Figure 8.**
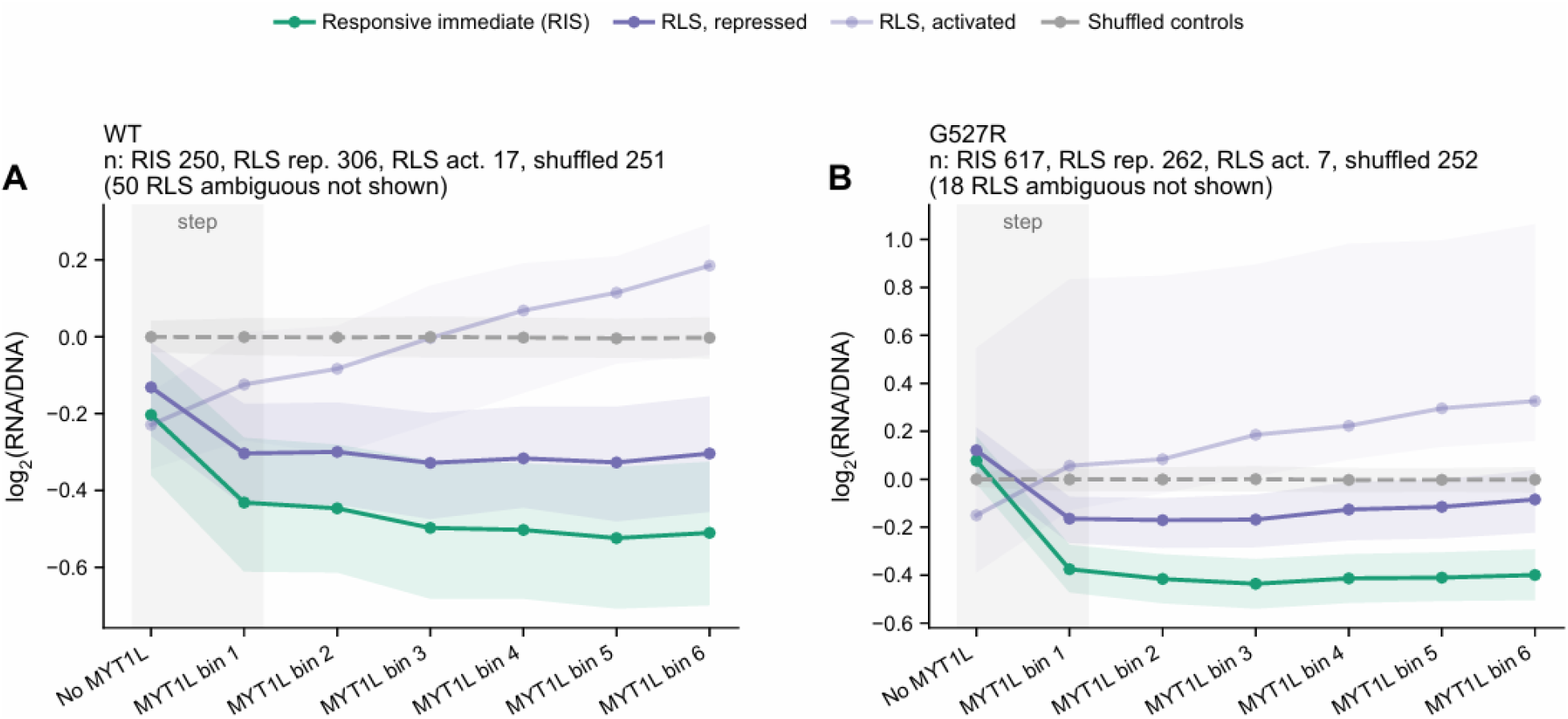
RLS elements activated at the Step are further activated at higher MYT1L levels. RIS and RLS (light purple, activated at Step; dark purple repressed at Step) trajectories for (**A**) MYT1L^WT^ and (**B**) MYT1L^G527R^. Lines, connect mean expression between conditions; shaded bands, 95% confidence interval; points, mean expression of each response class at each condition.

**Supplemental Figure 9.**
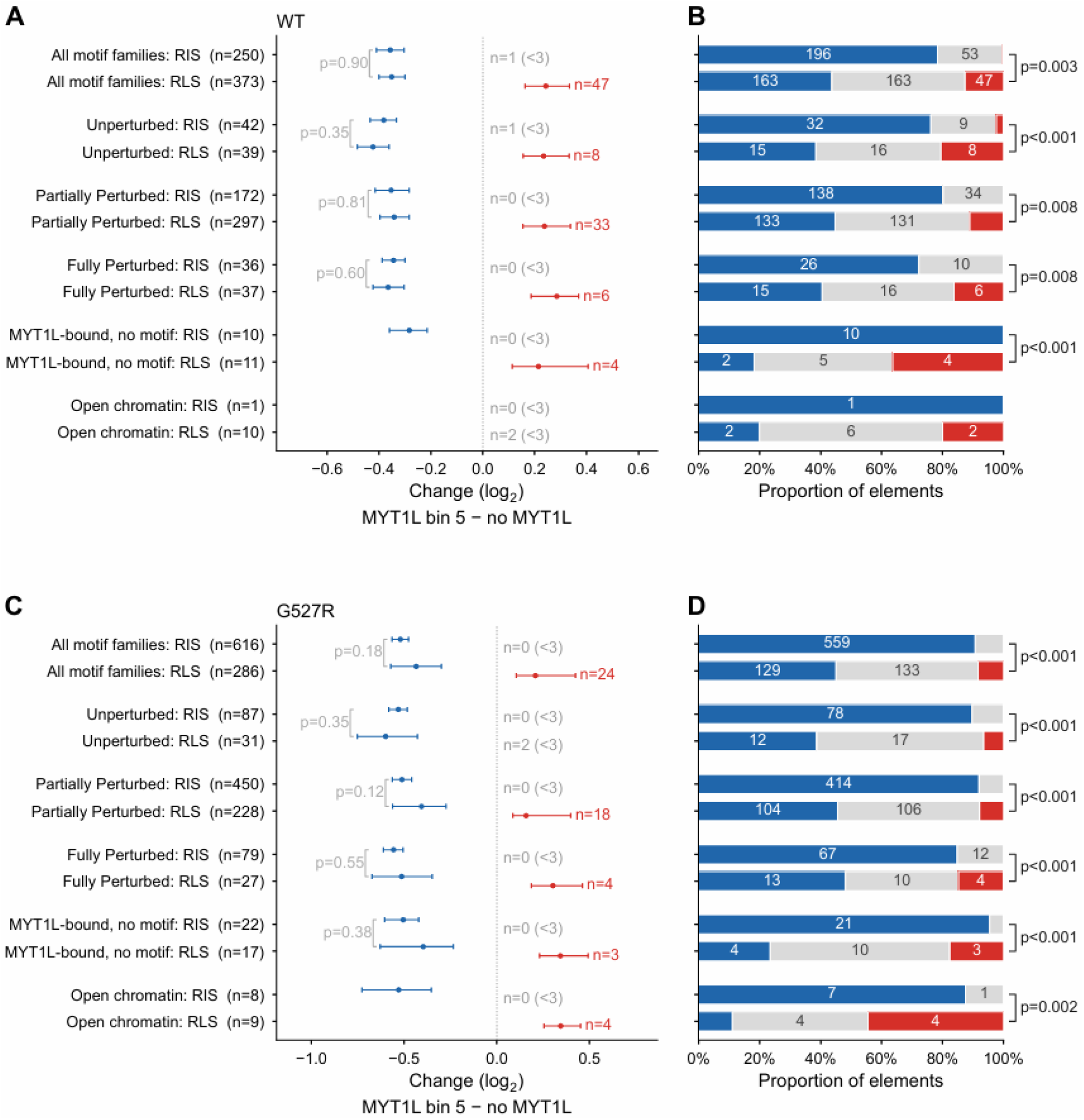
R**L**S **elements are activated at higher MYT1L doses and are more repressed than RIS.** (**A-D**) Same as Figure S7 using MYT1L bin 5 – no MYT1L.

**Supplemental Figure 10.**
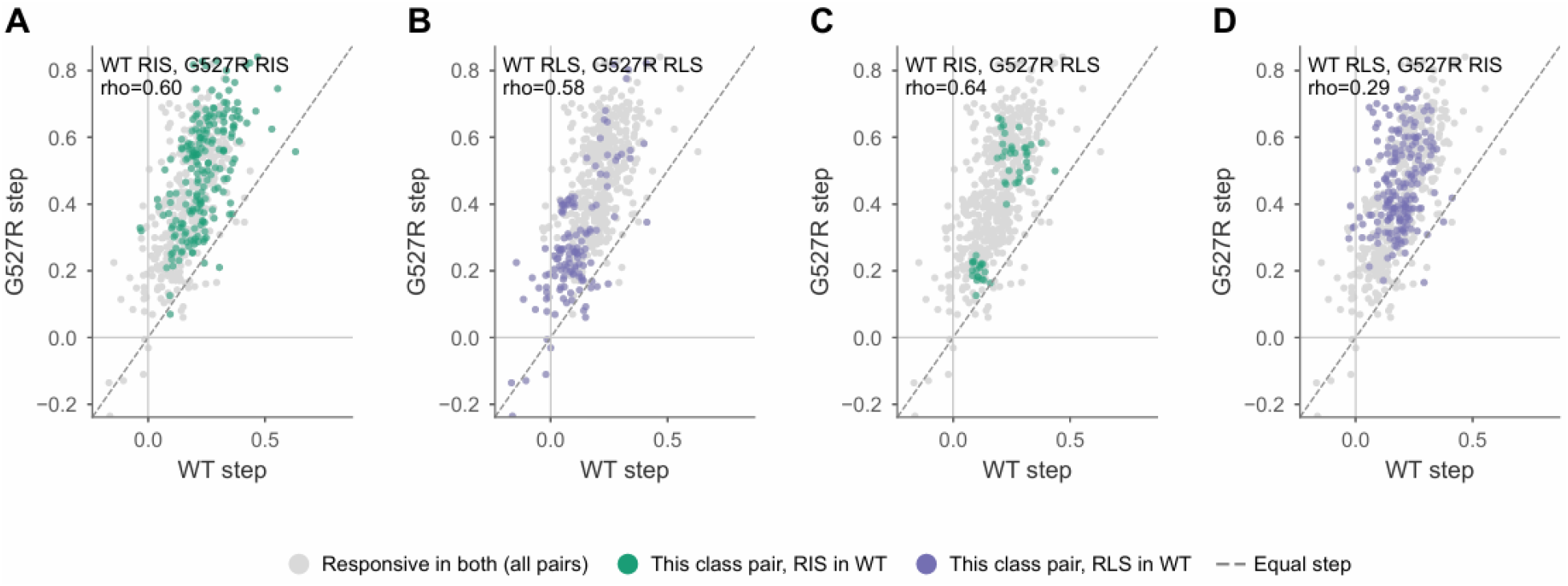
(**A**-**D**) Step of the same element in MYT1L^WT^ (x-axis) and MYT1L^G527R^ (y-axis) for elements responsive in both, one panel per combination of response types (WT/ MYT1L^G527R^: RI/RI, RL/RL, RI/RL, RL/RI). Grey, all elements responsive in both MYT1L^WT^ and MYT1L^G527R^; dashed line, equal Step; ρ, Spearman correlation of the highlighted elements.

**Supplemental Figure 11.**
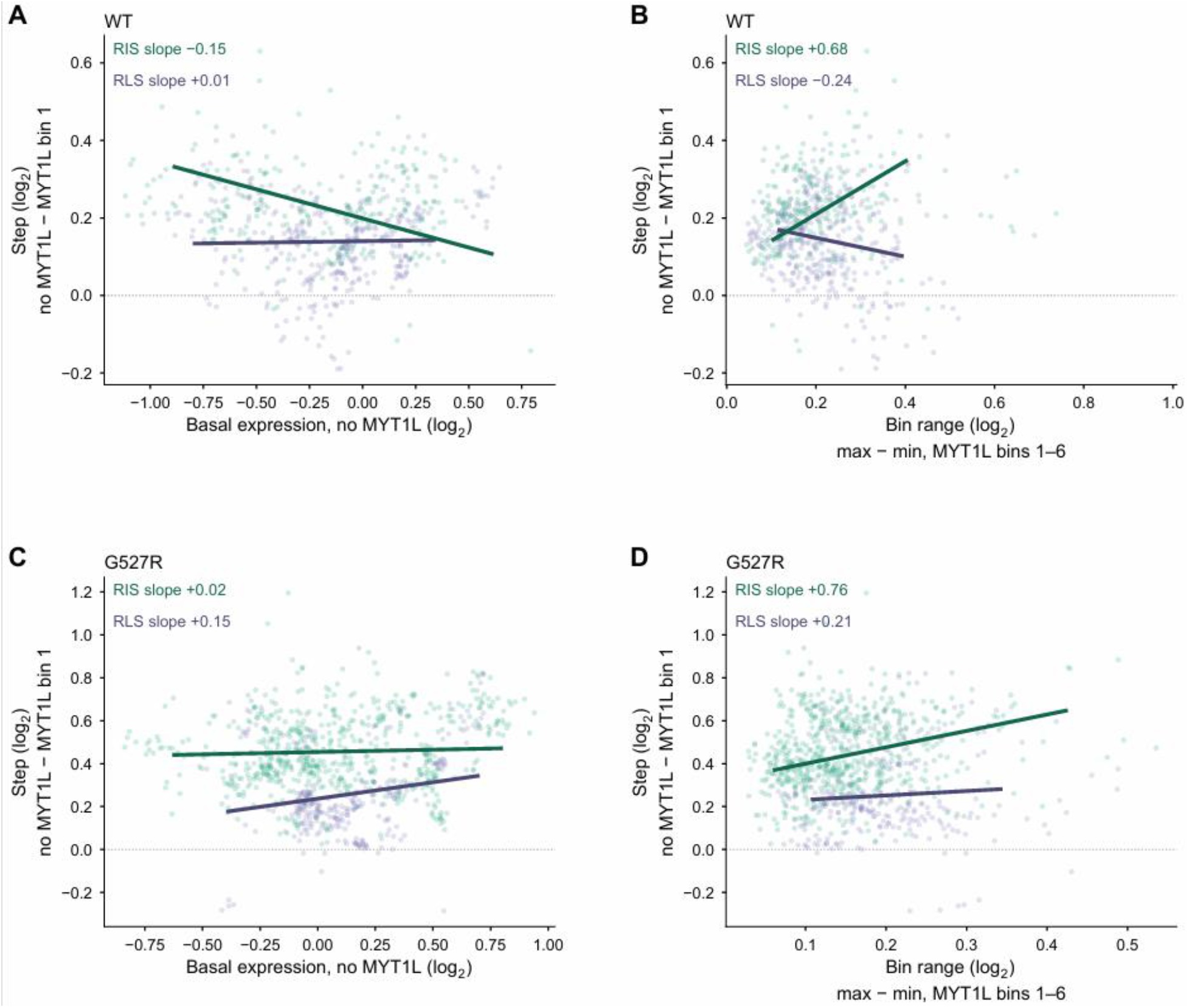
The lowest-dose Step is not associated with basal expression or dynamic range of the response. (**A**, **C**) Step versus basal expression in the baseline condition. (**B**, **D**) Step versus the range of expression across MYT1L bins 1-6 (maximum minus minimum of the condition means). Dots, elements; lines, least-squares fits on all elements, with slopes given in the legends. Significant associations were t-tests comparing slopes between RIS or RLS and shuffled elements.

**Supplemental Figure 12.**
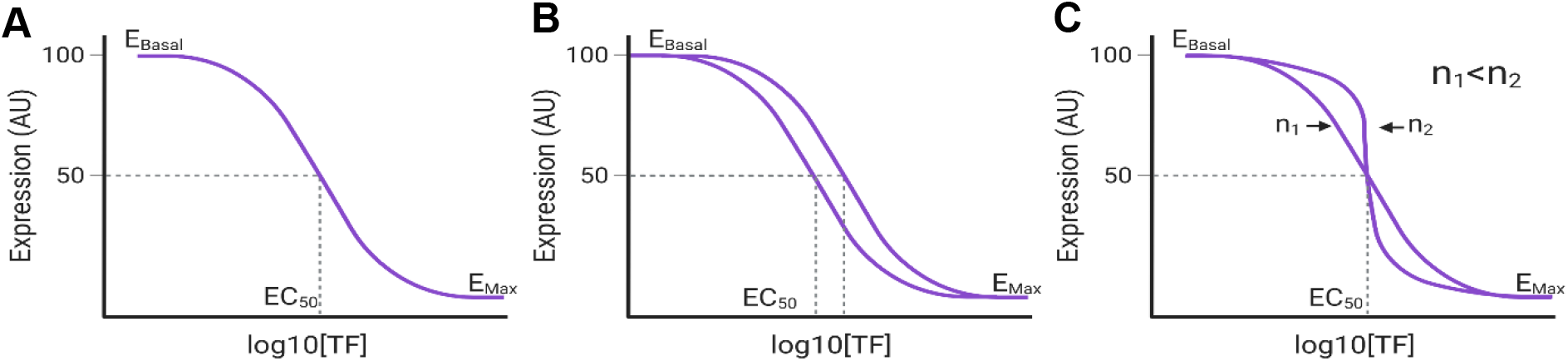
Cartoon depicting Hill curves. Examples of repressed Hill curves for (**A**) a single response, (**B**) two responses with different EC_50_ values, and (**C**) two responses with different Hill coefficients. Created with Biorender.com.

**Supplemental Figure 13.**
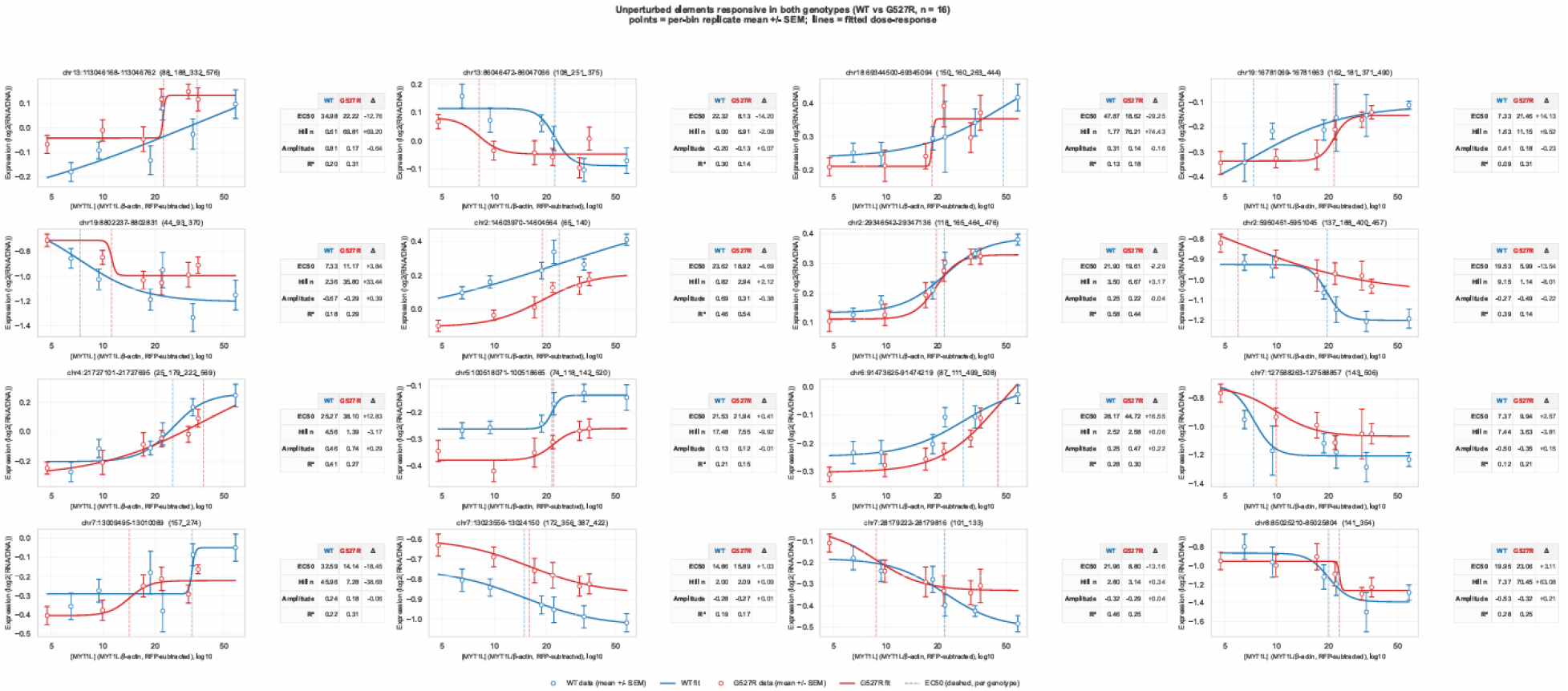
Unperturbed Hill fits for MYT1L^WT^ and MYT1L^G527R^. Fitted Hill curves for all Unperturbed elements fit in both MYT1L^WT^ and MYT1L^G527R^ RIS sets without fit quality filtering.

**Supplemental Figure 14.**
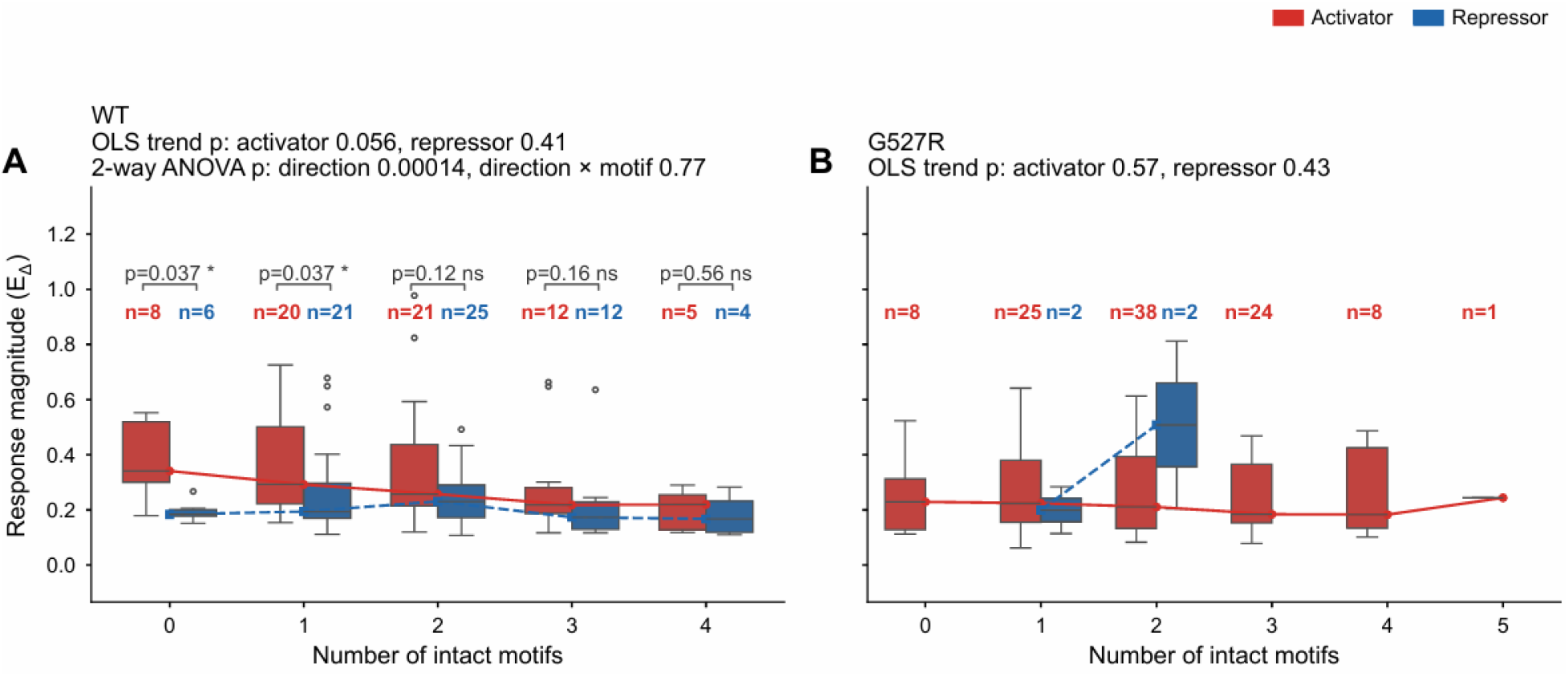
E_Δ by motif count. (A-B) E_Δ plotted against the number of intact MYT1L motifs in each element and split by direction. Boxes show the median and interquartile range, with whiskers to 1.5× IQR and outliers as open circles. Lines connect per-group medians (activators solid, repressors dashed), and n per group is shown above. Text above each panel displays p-values labelled “Linear trend (Up)” and “Linear trend (Down)” (OLS) test for a linear trend with motif number (OLS regression of parameter ∼ motif_count), computed separately for activators and repressors.

